# *Nitrosomarinus* as a Major Ammonia-oxidizing Archaeal Ecotype in the Open Ocean

**DOI:** 10.64898/2026.12.15.773926

**Authors:** Hui Shen, Lei Hou, Hanyan Li, Xin Sun, Zhiguo Zhang, Duo Zhao, Baozhan Wang, Rachel E.A. Horak, Yang Han, Jen Karolewski, Laura T. Carlson, Kelley A. Meinhardt, Xianhui S. Wan, Shady A. Amin, Katherine R. Heal, Maija I. Heller, Nathan A. Ahlgren, Xuanyu Tao, Seth G. John, Jed A. Fuhrman, Fei-Xue Fu, David A. Hutchins, Karen L. Casciotti, Jizhong Zhou, Yao Zhang, E. Virginia Armbrust, Allan H. Devol, James W. Moffett, Anitra E. Ingalls, David A. Stahl, Yue Zheng, Wei Qin

**Author notes:** These authors contributed equally (Hui Shen, Lei Hou, Hanyan Li, Xin Sun). Corresponding author: David A. Stahl; Yue Zheng; Wei Qin.

## Abstract

Ammonia-oxidizing archaea (AOA) are critical players in global nitrogen cycling and dominate ammonia oxidation in oligotrophic oceans. Diverse marine AOA occupy distinct oceanic regions and depths, responding differently to environmental variables such as nutrient and trace metal availability. To investigate niche differentiation and environmental controls of major AOA ecotypes, we conducted a comprehensive study along two Northeastern Pacific transects spanning coastal, high-nutrient low-chlorophyll (HNLC), and subtropical gyre regions. Notably, *Nitrosomarinus*, typically regarded as a coastal ecotype, was also abundant in HNLC waters, particularly near the primary nitrite maximum (PNM). Compared with the shallow-water oceanic ecotype *Nitrosopelagicus*, *Nitrosomarinus* occupied shallower layers within HNLC waters and was more prevalent at higher latitudes. Comparative genomics of four newly constructed *Nitrosomarinus* and *Nitrosopelagicus* metagenome-assembled genomes, together with reference AOA genomes, revealed that oceanic *Nitrosomarinus* are enriched in genes for UV-induced DNA damage repair and stress responses linked to nutrient depletion, traits likely associated with adaptation to oceanic waters near the PNM. Kinetic measurements indicated that AOA from both HNLC and subtropical gyre regions exhibit exceptionally high substrate affinity for ammonia, in the low nM range, consistent with their competitive advantage in oligotrophic oceans. Additionally, copper amendment experiments demonstrated copper limitation of marine ammonia oxidation, underscoring the essential role of copper in regulating AOA activity across oceanic regimes. Together, these findings highlight the niche differentiation, adaptive capacity, and trace metal dependencies of dominant marine AOA ecotypes, providing new insights into factors shaping their distribution and activity across major biogeochemical gradients in the Northeastern Pacific.

## Introduction

Ammonia-oxidizing archaea (AOA) are among the most abundant and ubiquitous microbial groups in the ocean (Könneke et al. 2005), accounting for up to 30% of total microbial plankton and representing a major fraction of transcripts in marine metatranscriptomes across diverse marine environments (Karner et al. 2001; Hollibaugh et al. 2011; Baker et al. 2012). Marine AOA are the primary drivers of the first and rate-limiting step of nitrification (ammonia oxidation to nitrite). Here we define ammonia to be total ammonia (NH_3_ + NH_4_^+^), unless otherwise specified, and note that its oceanic chemical speciation is dominated by the protonated form (Martens-Habbena et al. 2015). Thus, AOA control the transformation of fixed nitrogen species, which are often the limiting nutrient constraining primary production in many parts of the ocean (Yool et al. 2007; Moore et al. 2013; Browning and Moore 2023). They also generate up to 80% of the sea-to-air flux of nitrous oxide (N_2_O) (Santoro et al. 2011; Ji et al. 2018; Wan et al. 2023), a potent greenhouse gas that significantly contributes to global warming (Tian et al. 2024).

The globally distributed marine AOA comprise several major distinct ecotypes that occupy diverse marine environments, ranging from estuarine to coastal and oceanic regions, and spanning near-surface populations to the hadopelagic (Qin et al. 2020; Zheng et al. 2024). Previous single-gene based molecular surveys (Francis et al. 2005) and global ocean metagenomic analyses (Qin et al. 2020) have provided a general framework of marine AOA ecotype distribution: *Nitrosarchaeum* dominates low-salinity estuarine regions, while *Nitrosopumilus* dominates high-salinity estuaries; *Nitrosomarinus* ecotypes are prevalent in coastal waters (Ahlgren et al. 2017); *Nitrosopelagicus* (also known as Water Column A, WCA) dominates the shallow open ocean within the epipelagic zone, and Water Column B (WCB) predominates in mesopelagic and bathypelagic zones (Santoro et al. 2010).

Although this general framework of AOA ecotype distribution is widely accepted, sequence-based studies alone cannot distinguish among ecotypes. For example, *Nitrosomarinus* and *Nitrosopumilus* are closely related sub-lineages within the *Nitrosopumilaceae* (Qin et al. 2020). Consequently, earlier single-gene studies targeting 16S rRNA and *amoA* (encoding the alpha subunit of ammonia monooxygenase) sometimes grouped them together (Reji et al. 2019). However, they are clearly differentiated by their distribution patterns (Ahlgren et al. 2017; Qin et al. 2020), and in this study we treat *Nitrosomarinus* and estuarine *Nitrosopumilus* as distinct ecotypes. Distribution patterns of rarer oceanic lineages, such as the recently identified basal lineage *Nitrosomirus* (typically < 1% total AOA) remain unexplored (Zheng et al. 2024). Thus, higher resolution and broader studies of AOA population distribution are essential for the identification of additional ecotypes. Notably under-sampled regions include the high-nutrient low-chlorophyll (HNLC) regions of the Pacific Ocean, where biological production is generally limited by trace metals, especially from the deep chlorophyll maximum (DCM) to the base of the euphotic zone where marine AOA are most abundant and active.

High resolution population studies can serve to direct physiological studies that advance understanding of niche preference. For example, marine AOA are widely considered as extreme oligotrophs, with both cultured representatives and natural populations exhibiting exceptionally high affinities for ammonia (i.e., low apparent *K*_m_/*K*_s_ values (half saturation constant)) (Martens-Habbena et al. 2009; Newell et al. 2013; Horak et al. 2013; Zhang et al. 2020; Jung et al. 2022; Qin et al. 2024; Wan et al. 2024). The model marine AOA species *Nitrosopumilus maritimus* SCM1 has an apparent *K*_m_ for total ammonia of ∼133 nM, which is orders of magnitude lower than that of ammonia-oxidizing bacterial (AOB) counterparts competing for the same substrate (Martens-Habbena et al. 2009). Recent studies indicate that cellular ammonia affinity is not a fixed property of AOA species, but a property that can be adaptively regulated in response to ambient ammonia availability (Qin et al. 2024). Consistent with this, field observations show that, as ammonia concentrations decline with increasing depth, marine AOA communities exhibit decreasing *K*_s_ values and correspondingly higher substrate affinities (here, *K*_s_ values used to describe half saturation constant in field-based community studies) (Zhang et al. 2020; Wan et al. 2024). However, because these patterns are typically inferred from bulk community measurements, it remains unclear whether they reflect physiological regulation within the same populations or shifts in population composition. This uncertainty highlights the need for integrated molecular and kinetic analyses to resolve links between AOA ecotype differentiation and substrate affinity across oceanic regions, particularly in oligotrophic gyres where ammonia availability is persistently low (Karl and Church, 2017).

In addition to ammonia availability, trace metals represent another key environmental factor influencing marine AOA activity. Previous studies on the trace metal requirements of *Nitrosopumilus maritimus* have revealed unusually high cellular iron (Fe) demands, which are one to two orders of magnitude higher than those of characterized phytoplankton (Shafiee et al. 2019; Qin et al., 2026). This elevated Fe requirement is likely driven by the presence of Fe-rich ferredoxins. Beyond Fe-dependent electron shuttles, AOA also possess a unique copper (Cu)-centric respiratory system (Walker et al. 2010). Physiological measurements further demonstrate that ammonia oxidation in *N. maritimus* becomes Cu-limited when free Cu^2^⁺ concentrations fall below ∼0.2 pM L^-1^, reflecting a high cellular Cu requirement (Amin et al. 2013). This Cu-limitation threshold is higher than free Cu^2+^ concentrations frequently reported for many coastal and open ocean waters, suggesting that archaeal ammonia oxidation may be susceptible to Cu limitation in many ocean regions (Amin et al. 2013).

However, because *N. maritimus* represents an estuarine/coastal ecotype of marine AOA, the extent to which this physiological constraint applies to oceanic AOA remains uncertain, and direct evidence for Cu limitation of marine nitrification in the ocean is still lacking.

In this study, we conducted field investigations spanning two major transects in the Northeastern Pacific to examine how ammonia and Cu availability regulate ammonia oxidation dominated by distinct marine AOA ecotypes, extending from the coastal region through the HNLC zone and into the subtropical gyre across large gradients in productivity and trace metal concentrations. Some measurements from this cruise were previously reported by Horak et al. (2018), who focused primarily on samples collected near the primary nitrite maximum and examined the effects of light, temperature, and reactive oxygen species on archaeal ammonia oxidation. Here, we build on and extend that work by examining AOA community composition and activity throughout the upper 300 m of the water column, with a particular focus on how ammonia and Cu availability shape AOA population structure and ammonia oxidation. We combined complementary approaches, including qPCR, lipid analyses, metagenomics, ^15^N-based ammonia oxidation rate measurements, N_2_O concentration and isotopologue analysis, kinetic assays, and Cu amendment experiments using trace metal-clean techniques, to systematically study the distribution, activity, genomic diversity, substrate affinities, and Cu sensitivity of different marine AOA ecotypes across diverse upper-ocean provinces (0−300 m). Our high-resolution, depth-resolved amplicon and metagenomic sequencing revealed an unexpected prominence of the coastal ecotype *Nitrosomarinus* in oceanic HNLC waters near the primary nitrite maximum (PNM). Kinetic analyses demonstrated extremely high ammonia affinity among AOA ecotypes in the subtropical gyre, and we further provide field-based evidence for Cu limitation of ammonia oxidation across multiple oceanic regions.

## Materials and Methods

### Sample collection and core measurements

In this study we report analyses conducted during research cruise KM1314 aboard the R/V *Kilo Moana* from August 6 to September 5, 2013, which covered two transects comprising a total of 16 stations across the Northeastern Pacific (Fig. 1). Vertical profiles of dissolved oxygen (DO), fluorescence, photosynthetically active radiation (PAR), salinity, and temperature from the surface to 300 m depth were collected from all 16 stations using multiple sensors attached to a CTD rosette sampling system. At each station, seawater was collected at ten depths (0−300 m) using 10 L Niskin bottles (SBE-43, Sea-Bird Scientific, USA) for nutrient measurements (NH_4_⁺, NO_2_⁻, and NO_3_⁻). Fluorescence, PAR, and NO_2_⁻ concentration data from the upper 0−140 m at Stations 5, 8, 10, and 13 were previously reported by Horak et al. (2018); the present study reports the complete 0−300 m profiles. Depth profile samples for ammonia oxidation rate measurements were collected across these ten depths at Stations 1, 3, 5, 8, 10, 11, 13, 14, 15, and 16. In addition, depth-profile samples for total prokaryotic cell counts were collected at Stations 3, 5, 8, 10, 11, and 13. Among these stations, Stations 5, 8, and 13 were selected as representative sites for complementary biogeochemical, kinetic, and molecular analyses, corresponding to the coastal-HNLC transition zone (Station 5), the HNLC region (Station 8; Ocean Station Papa, OSP), and the subtropical gyre (Station 13), respectively. At Stations 5, 8, and 13, seawater collected at each depth was used for additional depth-profile measurements of archaeal lipid analysis, AOA and AOB *amoA* gene abundance, and AOA community structure based on *amoA* amplicon sequencing. Depth-profile samples were collected at coastal, HNLC, and gyre stations (Stations 1, 5, 8, 13) for N_2_O measurements, and water samples were also collected from nitrite maximum depths at multiple stations for ammonia kinetic analysis and metagenomic sequencing, with additional metagenomic samples collected at 300 m at Stations 8 and 13 (an overview of the analyses performed at each station is provided in Fig. 1).

**Fig. 1.**
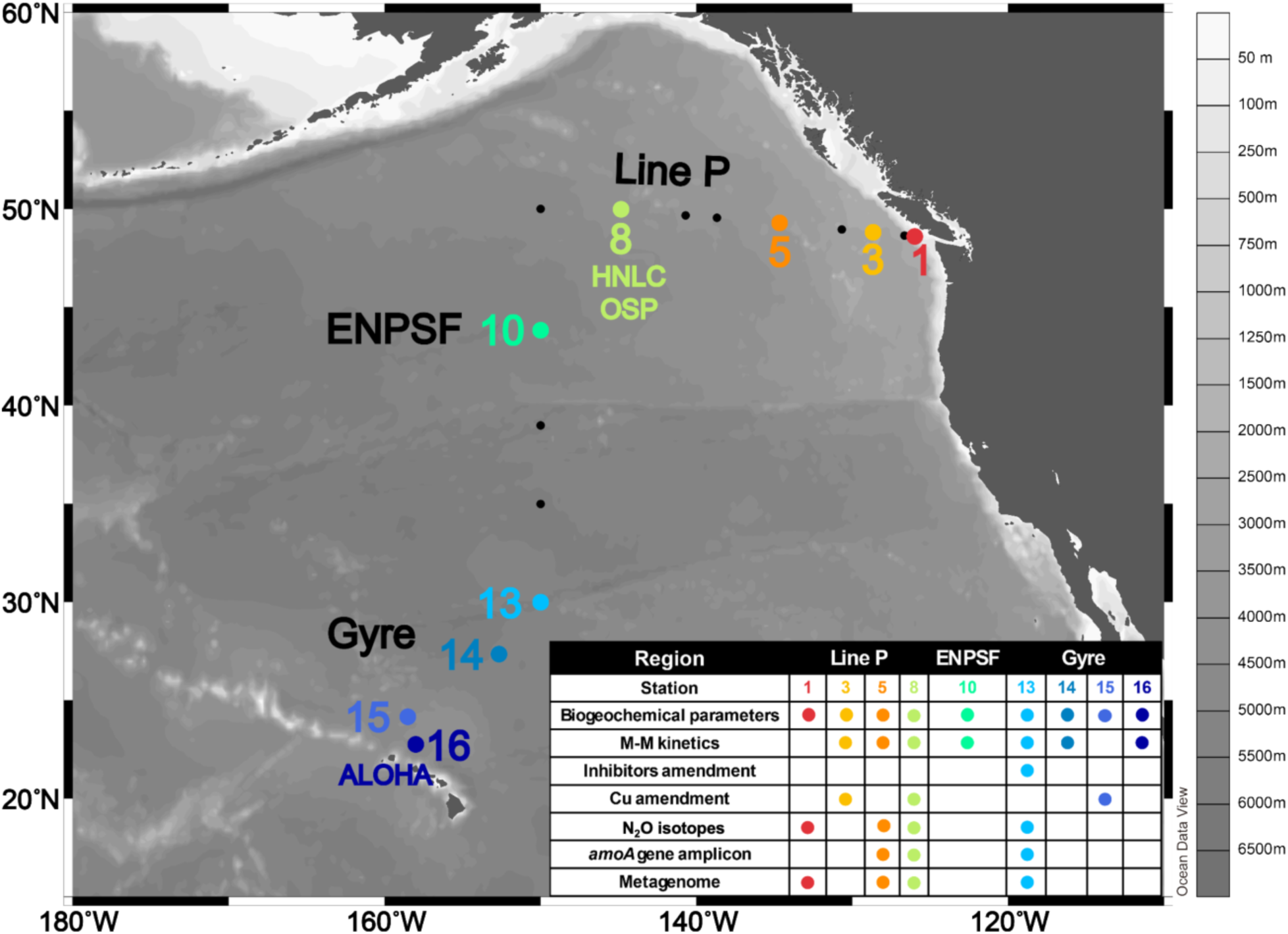
Map of study area and sampling stations in the Northeastern Pacific. Line P indicates transect from Station 1 to Station 8. HNLC, high-nutrient low-chlorophyll; OSP, Ocean Station Papa, a typical HNLC station; ENPSF, eastern North Pacific Subtropical Front; ALOHA, A Long-term Oligotrophic Habitat Assessment. Parameters measured at each station are listed in the lower right corner. M-M kinetics, Michaelis-Menten kinetics for ammonia oxidation.

### Nutrients (NH_4_⁺, NO_2_⁻, NO_3_⁻) and N_2_O measurements

At Stations 5, 8, and 13, at each depth, 150 mL of seawater was filtered through 0.22 μm filter for nutrient analysis, with processing completed within 2 h. Ammonia concentrations were determined using the o-phthaldialdehyde fluorescence method (Holmes et al. 1999). The analytical precision of replicate measurements with the o-phthaldialdehyde fluorescence method was approximately 5%, with a detection limit of 10 nM. Nitrite concentrations were measured spectrophotometrically (standard concentration range: 0−800 nM, n = 6 standards, *R^2^* > 0.99; Grasshoff et al. 2009; Horak et al. 2013). Samples for nitrate analysis were filtered (0.22 μm) and frozen at -20 °C until shore lab analysis (Horak et al. 2013).

At Stations 1, 5, 8, and 13, duplicate seawater samples were collected at each depth for N_2_O concentration and isotopic analysis, following the method described in Gluschankoff et al. (2023). For isotopic analysis, whole seawater samples were purged with He, and the extracted gases were purified, trapped cryogenically, and separated by gas chromatography prior to introduction to a ThermoFinnigan Delta V PLUS isotope ratio mass spectrometer (McIlvin and Casciotti, 2010). Each sample was analyzed in reference to an injection of pure N_2_O and calibrated with N_2_O reference materials having known isotopic composition (Mohn et al., 2014). Corrections for linearity, blank, and scrambling were conducted using the python package pyisotopomer (Kelly et al., 2023). All samples were analyzed in duplicate and reported using delta notation in units of per mil (‰), δ = (R_sample_/R_std_ – 1)*1000 (‰), where R_sample_ and R_std_ represent the ^15^N/^14^N or ^18^O/^16^O of the sample or standard, respectively. For δ^15^N, R_std_ represents the ^15^N/^14^N of atmospheric N_2_ and for δ^18^O, R_std_ represents the ^18^O/^16^O of Vienna Standard Mean Ocean Water (VSMOW). From these analyses, δ^15^N^bulk^, δ^15^N^α^, δ^15^N^β^, site preference (SP) and δ^18^O-N_2_O measurements were made (Kelly et al., 2023). The average precisions of duplicate measurements were 0.4‰, 0.7‰, 1.2‰, 1.8‰ and 0.3‰, respectively.

### Total prokaryotic cell counts

At Stations 5, 8, and 13, 2 mL seawater from each depth was fixed with glutaraldehyde (final concentration 2% v/v) and filtered onto 0.02 μm Anodisc filters (Whatman, UK). Filters were mounted on glass slides and stained with Moviol-SYBR Green mix (Lunau et al. 2005). Cells were counted using an Olympus BHS/BHT epifluorescence microscope in at least 20 random fields (10–100 cells per field).

### Lipid biomarkers

At Stations 5, 8, and 13, seawater samples (1 L per depth) were filtered onto 0.22 μm Durapore membrane filters (Millipore Co.) for archaeal lipid extraction. Isoprenoidal GDGTs (glycerol dibiphytanyl glycerol tetraethers) were subsequently extracted from the filters. Lipid extracts were analyzed by atmospheric pressure chemical ionization on an Agilent 1100 Series liquid chromatograph coupled to an Agilent ion trap mass spectrometer. Detailed methodologies for archaeal lipid extraction and analysis are described in Qin et al. (2015). TEX_86_ values were calculated based on the relative abundances of GDGT-1, GDGT-2, GDGT-3, and crenarchaeol regioisomer (Cren’), using their respective peak areas according to the following equation (1) (Qin et al. 2015):

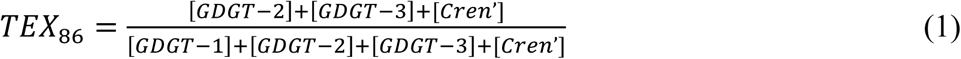

### Quantitative PCR, archaeal *amoA* gene amplificon sequencing, and metagenomic sequencing

At Stations 5, 8, and 13, one liter of seawater from each depth was filtered onto 0.22 μm Sterivex filters (GP-type, Millipore), flash-frozen in liquid nitrogen, and stored at -80 °C. DNA was extracted using a modified manual extraction protocol as previously described (Urakawa et al. 2010). Archaeal and β-proteobacterial *amoA* genes were quantified by qPCR using primer sets CrenAmoAQ-F/CrenAmoAModR (Mincer et al. 2007) and AmoA1-F/AmoA2-R (Rotthauwe et al. 1997), respectively, on a LightCycler system (Roche), following previously described methods (Horak et al. 2013). Standard curve construction, amplification procedures, melting curves, and gel electrophoresis tests were carried out as previously described (Horak et al. 2013).

Archaeal *amoA* amplicons were generated using a two-step PCR protocol with primers Arch-amoAF/Arch-amoAR, following amplification conditions described previously. (Francis et al. 2005). Different AOA *amoA* primer sets were used for qPCR and amplicon sequencing because qPCR targets shorter fragments to maximize amplification efficiency and quantification accuracy, whereas amplicon sequencing targets longer fragments to improve phylogenetic resolution. Library preparation and sequencing were conducted on an Illumina MiSeq platform (2 × 300 bp) at the Institute for Environmental Genomics at University of Oklahoma. The AOA *amoA* amplicon sequencing data was analyzed using QIIME2-2020.2 (Bolyen et al. 2019). The raw reads were demultiplexed, and subjected to quality control, including primer removal and trimming of low-quality bases. Forward reads were truncated using DADA2 (v. 1.22.0) at position 273 bp, and representative sequences were grouped using “denoise-single” method (Callahan et al. 2016). Following quality filtering, feature tables and representative sequences were generated separately for each sequencing batch and subsequently merged for downstream analyses. Taxonomic classification was performed using an AOA *amoA* classifier constructed from an in-house *amoA* reference dataset (Alves et al. 2018; Zheng et al. 2024).

For metagenomic sequencing, 4 L of seawater from the PNM depths at Stations 1, 5, 8, and 13, as well as from 300 m depth at Stations 8 and 13, were filtered through 0.22 μm Sterivex cartridges (GP-type, Millipore) for DNA extraction. Metagenomic libraries were constructed and sequenced on an Illumina NovaSeq 6000 platform using 150 bp paired end reads at Azenta (New Jersey, USA), generating approximately 120 Gb of raw data per sample. Raw reads were processed with Fastp (v0.23.1) to remove Illumina adaptors, low-quality reads, and duplicate reads (Chen et al. 2018). Clean reads of each sample were individually *de novo* assembled using MetaSPAdes (v3.15.4) (Nurk et al. 2017). Contigs were binned using MaxBin (v2.2.6) and MetaBAT (v2.12.1) and refined with Metawrap (v1.3) (Wu et al. 2016; Uritskiy et al. 2018; Kang et al. 2019). The completeness and contamination of metagenome-assembled genomes (MAGs) were determined by CheckM (v1.0.12) (Parks et al. 2015). Taxonomic annotation of MAGs was performed using GTDB-Tk (v1.4.0) against the Genome Taxonomy Database (GTDB) (Chaumeil et al. 2020). Four medium quality AOA MAGs (completeness ≥ 50% and contamination ≤ 10%) were recovered. In addition to amplicon-based analyses, trimmed metagenomic reads from Stations 1, 3, 5, 8, and 13 were mapped to the *amoA* reference database using Diamond (v0.9.24.125) to validate the relative abundances of different AOA lineages (Buchfink et al. 2015; Alves et al. 2018; Zheng et al. 2024). Alignments were filtered using thresholds of an e-value ≤ 1 × 10⁻^10^, sequence identity ≥ 80%, and read length ≥ 100 bp.

### Comparative genomic analysis and pathway construction

Protein-coding genes from AOA genomes were clustered into orthogroups using OrthoFinder (v2.5.4; Emms et al. 2019) based on all-against-all BLASTp sequence comparisons, with orthogroup assignments constrained by ≥ 50% pairwise coverage and ≥ 50% sequence identity. For each orthogroup, a representative sequence, defined as the sequence with the smallest summed genetic distances to all other members, was selected following the approach described by Sheridan et al. (2020). Functional annotation of orthogroup representative sequences was performed by integrating multiple annotation sources, including KEGG ortholog assignments generated using KofamScan (v1.3.0; Aramaki et al. 2020) against the KEGG database (release 2024-10-07), as well as BLASTp searches performed with DIAMOND (v2.0.15; Buchfink et al. 2021) against the NCBI non-redundant (NR) protein database (retrieved March 15, 2021) and the archaeal Clusters of Orthologous Genes (arCOG) database (retrieved October 13, 2024; Makarova et al. 2015). The above annotation results were consolidated into a final annotation table and subsequently summarized into 13 functional categories, including ammonia oxidation, assimilation and nitrate reduction; urea utilization; carbon fixation and carbon metabolism; sulfur assimilation and metabolism; phosphorus utilization; stress response; thermo- and osmo-adaptation; amino acid, vitamin and cofactor metabolism; information processing; S-layer biosynthesis; lipid biosynthesis; glycosyltransferases; and transport systems, following a previous comparative genomic framework (Zheng et al. 2024). Candidate transporter proteins were further refined by querying the Transporter Classification Database (TCDB) (Saier et al. 2021). The recently proposed ammonia monooxygenase subunits, including AmoX, AmoY, and AmoZ, were annotated against the HMM database (https://github.com/hodgskiss/Archaeal_AMO) curated in a previous study (Hodgskiss et al. 2023).

### Ammonia oxidation rates

At Stations 1, 3, 5, 8, 10, 11, 13, 14, 15 and 16, seawater was collected from 10 depths between the surface and 300 m for ammonia oxidation rate measurements. Briefly, triplicate 125 mL polycarbonate bottles were rinsed three times with *in situ* seawater and then filled without a headspace. ^15^N-NH_4_⁺ (99% ^15^N atom, Cambridge Isotope Laboratories, Andover, MA, USA) was added at a final concentration of 50 nM, and unlabeled nitrite (^14^N-NO_2_^-^) was added as a carrier at a final concentration of 500 nM. Immediately after tracer addition, ∼30 mL of seawater from each bottle was filtered through a 0.22 μm polyethersulfone filter to obtain T0 samples, which were flash-frozen, and stored at -20 °C for further analysis. The remaining seawater was incubated in the dark at *in situ* temperature (±1 °C) for 6, 12 and 24 h. Incubations were terminated at each time point by filtration through 0.22 μm membranes to obtain the T6, T12 and T24 samples.

Ammonia oxidation rates were determined from the accumulation of ^15^N in the NO_x_⁻ (NO_2_⁻ + NO_3_⁻) pool using the cadmium–azide method, in which NO_x_⁻ is reduced to N_2_O and its ^15^N enrichment is quantified by isotope ratio mass spectrometry (McIlvin and Altabet 2005; Horak et al. 2013; Martens-Habbena et al. 2015). Briefly, following incubation, 10 mL seawater samples were mixed with HCl-washed cadmium powder and 100 µL of 1 M imidazole buffer (final pH 8.5), shaken overnight, and then treated with freshly prepared, N_2_-purged sodium azide in acetic acid to convert NO_2_⁻ to N_2_O. Reactions were terminated with 0.3 mL NaOH (6 M). The ^44^/^45^N_2_O isotopic ratios in the headspace were measured using a

Thermo Finnigan Delta Plus continuous-flow IRMS (Bremen, Germany). N_2_O standards were run after every five samples to monitor instrument drift.

In the time-series incubations (T0 - T6 - T12 - T24), the δ^15^N–NO_x_^-^ increased linearly, demonstrating that assumptions for the rate calculations were met (Horak et al.2013). Rates were calculated from the change in δ^15^N–NO_x_^-^ between the beginning and end of the incubations using a modified equation (Ward et al. 1989; Horak et al. 2013; Martens-Habbena et al. 2015):

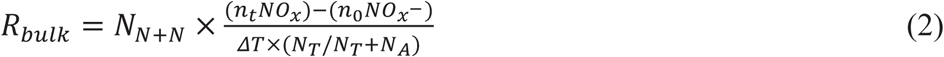

Where *R*_bulk_ is the ammonia oxidation rate measured under the bulk substrate concentrations (ambient substrate + tracer, (nM d^−1^)), *N*_N+N_ is ambient NO_2_^-^+ NO_3_^-^ concentration, *n*_t_NO_x_ is the atom fraction ^15^N of ^15^NO_2_^-^+ ^15^NO_3_^-^ at time t, *n*_0_NO_x_^-^ is the measured initial atom fraction ^15^N of ^15^NO_2_^-^+ ^15^NO_3_^-^, Δ*T* is the incubation duration (days), *N*_T_ is concentration of ^15^NH_4_^+^ added, and *N*_A_ is ambient NH_4_^+^ concentration.

### Ammonia oxidation kinetic assays

Ammonia oxidation kinetics experiments were conducted at the PNM at Stations 3, 5, 8, 10, 13, 14, and 16 (Fig. 1). We examined the dependence of ammonia oxidation rates on substrate concentration by adding ¹⁵N-NH₄⁺ to achieve five final concentrations ranging from 15.6 to 280 nM, with incubations performed in triplicate at each concentration. Subsequent steps followed the procedures described above. Kinetic parameters were estimated by fitting the measured rates (*V*) as a function of substrate concentration (*S*) to the Michaelis–Menten equation:

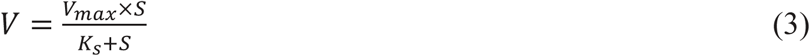

where *V* is the *R*_bulk_ derived from Eq. 2; *S* is the ambient ammonia concentration including tracer addition; *V*_max_ is the maximum oxidation rate, and *K*_s_ is the half-saturation constant. Nonlinear regression was performed using a one-site saturation model in SigmaPlot v14.0 (Systat Software, San Jose, CA, USA). Ambient ammonia concentrations exceeded the estimated *K*_s_ values in some samples, which may have led to an overestimation of the rates. However, this potential bias is unlikely to affect the relative patterns observed across oceanic regions.

### Selective inhibition experiments

To estimate the relative contributions of AOA and AOB to ammonia oxidation, selective inhibition experiments were conducted at Station 13 using the same approach previously employed at Stations 5 and 8, as reported by Horak et al. (2018). Water samples collected from the PNM were amended with either PTIO (2-phenyl-4,4,5,5-tetramethylimidazoline-1-oxyl-3-oxide) or ATU (allylthiourea). PTIO was added at final concentrations of 0, 2, 10, 20, 30, 50, 100, and 250 μM, and ATU was added at 0, 10, 20, 50, 100, 250, and 500 μM. Each concentration was tested in triplicate. Samples were incubated for ∼24 h in the dark at the *in situ* temperatures. At the end of the incubation, a 20 mL subsample was flash-frozen, and stored at -20 °C for ^15^N-based ammonia oxidation rate measurements (see above for details). Ammonia oxidation rates measured under each inhibitor concentration were normalized to the non-inhibitor control and expressed as the percentage of control activity, where 100 % represents no inhibition and 0 % represents complete inhibition.

### *In situ* copper concentration measurements and copper amendment experiments

At Stations 3 and 8, high-resolution depth-profile seawater samples were collected from the surface to 150 m using trace metal-clean Niskin bottles. Samples were subsequently acidified to pH < 2 with trace metal-grade HCl (Optima, Fisher) and stored for at least 2 months before analysis (Jacquot et al. 2013, 2014). Dissolved Cu concentrations were determined using single-batch nitrilotriacetic acid resin extraction and isotope dilution ICP-MS (Finnigan Element, Thermo Scientific) (Jacquot et al. 2013, 2014).

To test for potential copper limitation of ammonia oxidation, ammonia oxidation rate measurements with copper amendments were conducted from three depths (above, at, and below the PNM) at Stations 3, 8, and 15 using trace metal clean techniques. Parallel control incubations without Cu addition were conducted. Copper-amended treatments received a final addition of 1 nM CuSO₄, while both copper-amended and control treatments (no copper-amended) received 50 nM ^15^N-NH_4_^+^. In addition, 500 nM ^14^N-NO_2_^-^ was added as a carrier. Ammonia oxidation rates were measured following the procedures described above.

## Results

### Hydrographic structure and vertical distribution of ammonia oxidation across the transect

Our research cruise spanned two major transects in the Northeastern Pacific, capturing a broad gradient in productivity and macro- and micronutrient availability, from coastal waters through HNLC regions and ultimately to the oligotrophic subtropical gyre (Fig. 1). The T-S (temperature-salinity) diagram revealed distinct water mass characteristics across the coastal, HNLC, and gyre stations (Supporting Information Fig. S1). These hydrographic differences provide the physical framework underlying large spatial variability in nutrient distribution, microbial community structure, and nitrification activity (see details below). Stations 5, 8, 13 were selected as representative sites for more comprehensive comparative analyses. Stations 5 and 8 are located within the northeastern Pacific HNLC region, representing the coastal-HNLC transition zone and the HNLC core region at Ocean Station Papa (OSP), respectively, whereas Station 13 is located in the oligotrophic subtropical gyre (Fig. 1). As anticipated, hydrographic data from Stations 5, 8, and 13 revealed a gradual deepening of both the euphotic zone (defined by the 0.1% PAR depth) and the deep chlorophyll a maximum (DCM) from the HNLC region toward the oligotrophic subtropical gyre (Fig. 2a, e, i). Consistent with the defining characteristics of HNLC regions, surface nitrate concentrations at Stations 5 and 8 were above 1 µM, whereas nitrate at Station 13 was below the detection limit (< 1 nM), reflecting typical oligotrophic conditions in the subtropical gyre (Fig. 2b, f, j). All three stations exhibited distinct subsurface maxima in ammonia and nitrite concentrations (PAM, primary ammonia maximum; PNM, primary nitrite maximum). Both PAM and PNM occurred at shallower depths and reached higher concentrations at the HNLC stations (Stations 5 and 8) compared to the oligotrophic gyre station (Station 13) (Fig. 2b, f, j). Across all three stations, the PAM consistently occurred shallower than the PNM and was typically located near or just below the DCM (Fig. 2b, f, j).

**Fig. 2.**
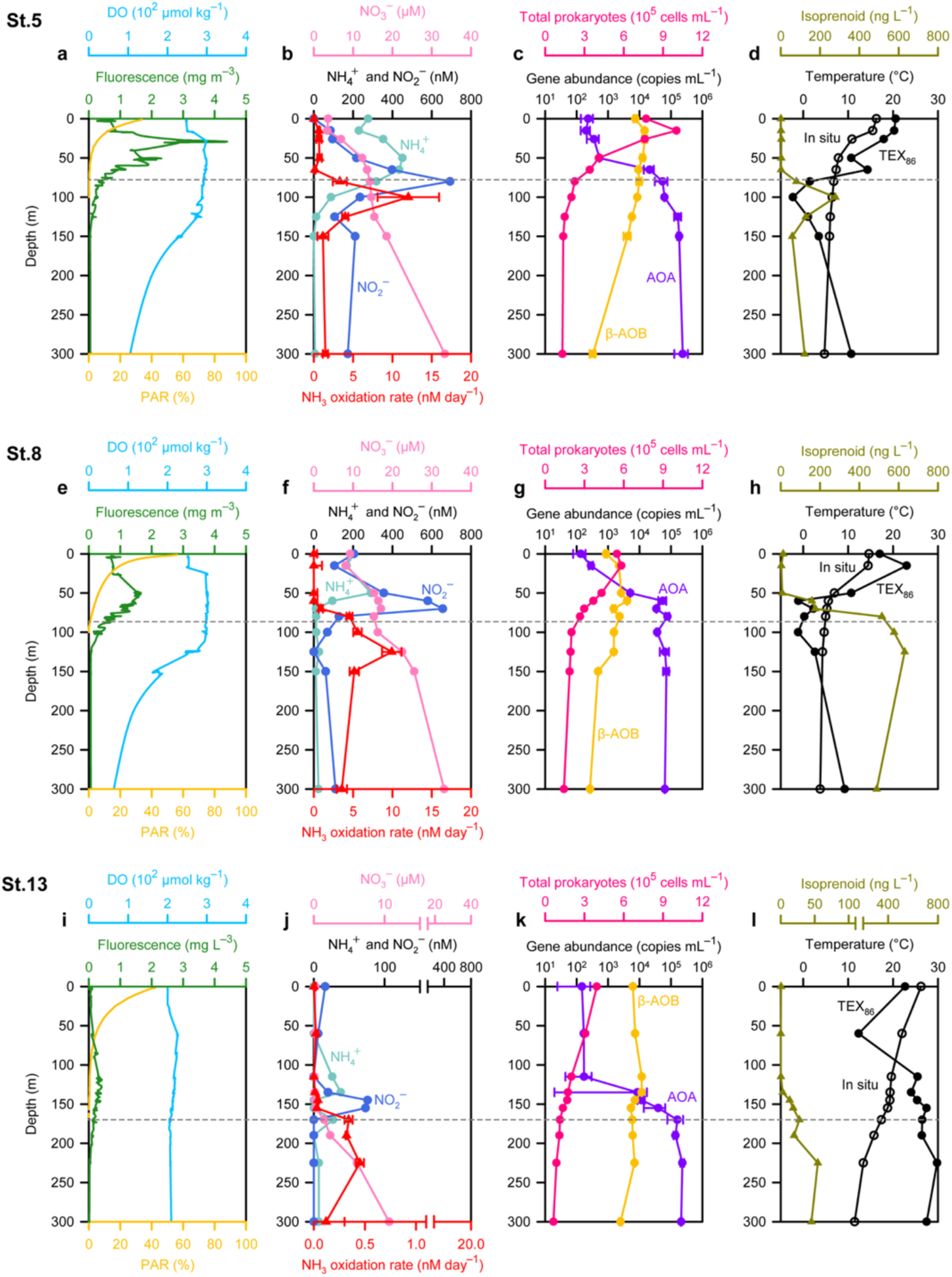
Depth profiles of hydrographic, physicochemical, and biological parameters within the upper 300 m of the water column at Stations 5, 8 and 13. Shown parameters include fluorescence, dissolved oxygen (DO), and photosynthetically active radiation (PAR); dissolved inorganic nitrogen (NH_4_^+^, NO_2_^-^, and NO_3_^-^) and ammonia oxidation rates; abundances of archaeal and β-proteobacterial *amoA* genes quantified by qPCR, and total prokaryotic cell abundance; isoprenoid lipid concentration, as well as *in situ* and TEX_86_-derived temperatures (see Supporting Information). Station 5 lies along a transect from the coastal region toward a high-nutrient low-chlorophyll (HNLC) region (a−d). Station 8 is located within the HNLC region at Ocean Station Papa (OSP) (e−h). Station 13 is situated in the oligotrophic subtropical gyre (**i−l**). Gray dashed lines indicate the depth of the bottom of the euphotic zones (0.1% PAR) at each site. Note that despite inherent small variation in qPCR-based gene abundance quantification, trends spanning orders of magnitude remain robust.

Ammonia oxidation rates consistently peaked near the base of the euphotic zone, typically below the PNM (Fig. 2b, f, j). Among these stations, peak ammonia oxidation rates were highest at the coastal-HNLC transition station (Station 5; 12.02 ± 3.91 nM d^-1^; average ± SD, (n =3)), followed by the Ocean Station Papa (Station 8; 9.91 ± 1.23 nM d^-1^), and were lowest in the oligotrophic gyre (Station 13; 0.45 ± 0.04 nM d^-1^) (Fig. 2b, f, j), consistent with the gradient in nutrient availability and productivity across the transects. For comparison, the coastal station (Station 1), which is influenced by anthropogenic activities and terrestrial inputs, exhibited the highest nutrient concentrations and peak ammonia oxidation rates (48.12 ± 2.51 nM d^-1^) among all sampled stations. The underlying data are available via BCO-DMO and Zenodo (DOI: 10.5281/zenodo.20711902).

### Vertical distributions of total prokaryotes, ammonia oxidizers, and archaeal membrane lipids

At Stations 5, 8, and 13, total prokaryotic cell abundance was highest in surface waters and declined with depth, broadly co-varying with light availability (PAR) and associated primary production across the euphotic zone. Surface cell abundances were highest at Station 5 (7.7 × 10^5^ cell mL^-1^), followed by Station 8 (5.5 × 10^5^ cell mL^-1^), and lowest at Station 13 (3.9 × 10^5^ cell mL^-1^) (Fig. 2c, g, k). β-proteobacterial AOB (β-AOB) and AOA abundances were quantified by quantitative PCR (qPCR) targeting the *amoA* gene. β-AOB *amoA* gene copy numbers remained relatively stable from the surface to 300 m across all three stations, exhibiting only a modest decline with depth (Fig. 2c, g, k). In contrast, AOA *amoA* gene copy numbers were low in surface waters (∼10^2^ copies mL⁻¹) but increased markedly with depth along the nutricline, reaching maxima near the base of the euphotic zone (∼10^5^ copies mL⁻¹) and remaining elevated down to 300 m. From the bottom of the euphotic zone downward, AOA *amoA* gene abundance exceeded those of β-AOB by one to two orders of magnitude (Fig. 2c, g, k).

Isoprenoidal GDGT membrane lipids, commonly used as independent biomarkers of marine archaeal distribution (Matsumi et al. 2011; Pearson and Ingalls 2013), displayed vertical patterns that broadly mirrored AOA *amoA* gene distributions across these three stations (Stations 5, 8, and 13). Isoprenoid concentrations were consistently low in surface waters and generally increased with depth, reaching maxima of 278.23 ng L^-1^ at Station 5, 630.42 ng L^-1^ at Station 8, and 54.64 ng L^-1^ at Station 13 (Fig. 2d, h, l) (Data available via BCO-DMO and Zenodo; DOI: 10.5281/zenodo.20711902). TEX_86_-derived temperature profiles are presented in the Supporting Information (Supporting Information Results and Discussion).

### Depth-resolved distributions and isotopic signatures of N_2_O

Depth profiles of N_2_O concentration across all sampled stations (Stations 1, 5, 8, 13) exhibited relatively low concentrations in surface waters followed by a gradual increase with depth (Supporting Information Fig. S2). Among stations, N_2_O concentrations ranged from

14.74 to 25.61 nM at coastal Station 1, 8.73 to 24.98 nM at Station 5, 8.12 to 33.16 nM at Station 8, and 5.71 to 13.21 nM at oligotrophic Station 13 (Supporting Information Fig. S2). Upper-water-column N_2_O concentrations were generally higher at coastal Station 1 than at the HNLC stations (Stations 5 and 8), whereas the lowest concentrations throughout the water column were observed at Station 13. These patterns are broadly consistent with the declining gradient in nutrient availability and nitrogen cycling intensity (nitrification rates) from coastal to more oceanic regions, particularly in the upper water column.

Isotopic data from our sampled stations as well as other well-oxygenated waters were clearly distinguished from those associated with oxygen minimum zones (OMZs). At the HNLC stations, the deepest samples (300 m) showed elevated SP and δ^18^O values, with SP reaching 21.40‰ at Station 5 and 23.59‰ at station 8, and δ^18^O reaching 52.54‰ and 56.55‰, respectively. However, these values remained below the strongly elevated SP (> 30‰) and δ^18^O (> 60‰) values typically associated with N_2_O consumption under low-oxygen conditions (Supporting Information Fig. S3) (Toyoda et al. 2019; Gluschankoff et al. 2025). The oligotrophic gyre station (Station 13) exhibited systematically lower δ^18^O and SP values below 150 m depth compared to the HNLC stations (Stations 5 and 8) (Supporting Information Fig. S3), coincident with deeper ammonia oxidation maxima observed at Station 13 below 150 m depth (Fig. 2j). While incorporation of oxygen derived from nitrification could explain lower δ^18^O values, such a process alone would be expected to drive SP toward higher values. In contrast to the decreasing pattern observed at Station 13, both δ^18^O and SP values increased below 150 m depth at the HNLC Stations 5 and 8, where ammonia oxidation rates had declined below their maxima (Fig. 2b, f) (Data available via BCO-DMO and Zenodo; DOI: 10.5281/zenodo.20711902). Together, these patterns suggest that different processes affect N_2_O accumulation and isotopic signatures across these oceanic regions.

### Selective inhibition of archaeal and bacterial ammonia oxidation

We conducted inhibition experiments using PTIO and ATU, which selectively inhibit AOA and AOB, respectively (Martens-Habbena et al. 2015), to assess their relative contributions to ammonia oxidation at the PNM of Station 13. Consistent with results previously reported for Stations 5 and 8 (Horak et al. 2018), the *in situ* ammonia-oxidizing community at Station 13 was highly sensitive to PTIO, with ammonia oxidation completely inhibited at 100 µM PTIO (Supporting Information Fig. S4). In contrast, ammonia oxidation was relatively insensitive to ATU, with ∼60%−80% of maximum activity retained at 100 µM ATU and complete inhibition observed only at 500 µM ATU (Supporting Information Fig. S4) (Data available via BCO-DMO and Zenodo; DOI: 10.5281/zenodo.20711902). These inhibition patterns were consistent among three stations and closely matched the response of the characterized AOA isolate *Nitrosopumilus cobalaminigenes* strain HCA1 (Supporting Information Fig. S4) (Qin et al. 2017), while clearly differing from those observed in AOB isolates (Martens-Habbena et al. 2015). Collectively, these results indicate that ammonia oxidation in the subtropical gyre, similar to that in the HNLC region (Horak et al. 2018), is driven almost exclusively by AOA.

### Amplicon- and metagenomic-based characterization of marine AOA community composition

To further characterize marine AOA community structure in the upper water column of the HNLC and subtropical gyre regions, AOA *amoA* amplicon sequences were recovered from Stations 5, 8, and 13 at multiple depths spanning from DCM to 300 m, with higher resolution depth sampling around the PNM. Near the PNM, AOA abundance increased rapidly, becoming one of the most abundant microbial groups (Fig. 2c, g, k).

Based on *amoA* amplicon sequencing, the AOA community around the PNM in the HNLC regions (Stations 5 and 8) was consistently dominated by two lineages − *Nitrosomarinus* [*Nitrosopumilales* (NP)-Gamma-2.1.3.1] and *Nitrosopelagicus* (also known as WCA; NP-Epsilon-2) (Fig. 3a, b). Within the upper epipelagic zone (50−100 m), *Nitrosomarinus* was relatively enriched and, at some depths, reached relative abundances comparable to or exceeding those of *Nitrosopelagicus* (Fig. 3a, b). The relative abundance of *Nitrosomarinus* declined with increasing depth within the epipelagic region and became a minor component of AOA community at 150 m (Fig. 3a, b). At 300 m depth, the AOA community at the HNLC stations was dominated by the WCB-AOA lineage (NP-Alpha-2.2.2.1) (Fig. 3a, b). A broadly similar depth-dependent pattern was observed at the oligotrophic gyre station (Station 13), where *Nitrosopelagicus* dominated the upper water column but declined in relative abundance with depth, concomitant with an increasing relative abundance of the WCB-AOA (Fig. 3c). However, in contrast to the HNLC stations, *Nitrosomarinus* was not detected at Station 13 (Fig. 3c) (Amplicon sequencing data: NCBI SRA BioProject PRJNA1424662).

**Fig. 3.**
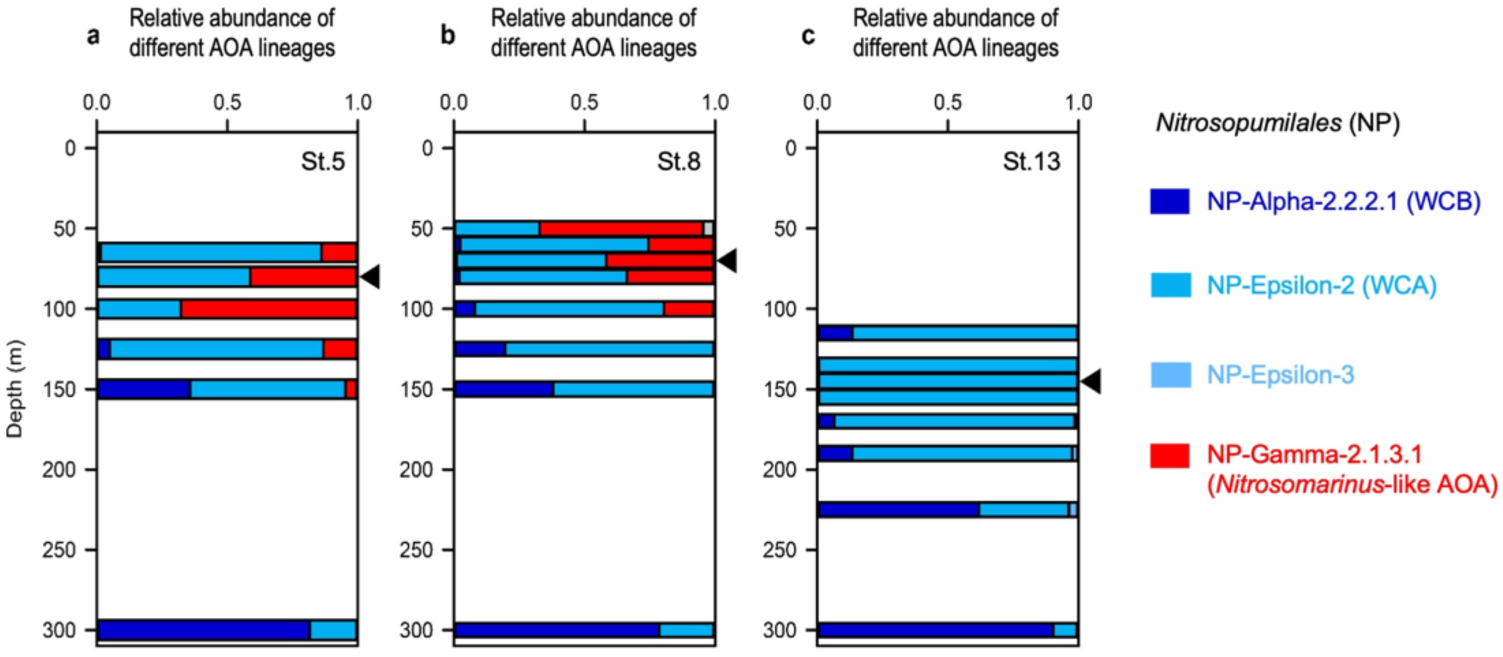
Vertical distribution of marine AOA lineages based on archaeal *amoA* amplicon sequencing at Stations 5 (a), 8 (b) and 13 (c). Dark triangles on the right y-axis indicate the PNM depth, where water samples were collected at Stations 5 and 13 for kinetic analyses (Fig. 6). Note that only the most abundant *Nitrosopumilales* (NP) lineages are labeled in the figure, as they collectively account for more than 95% of total *amoA* amplicon reads at each depth across all three stations.

To further validate the unexpectedly prominent presence of *Nitrosomarinus* AOA in open-ocean settings, we conducted metagenomic analyses of samples collected from PNM depths at Stations 1, 3, 5, 8, and 13, as well as 300 m depth at Stations 8 and 13 (Metagenomic sequencing data: NCBI SRA BioProject PRJNA1414456). Competitive fragment recruitment against the *amoA* gene was used to estimate the relative abundance of marine AOA lineages in metagenomes from the HNLC and subtropical gyre regions. In addition to the expected high relative abundance of *Nitrosomarinus* AOA at the coastal area (Station 1), metagenomic analyses confirmed the dominance of *Nitrosomarinus* at the PNM depth of both Stations 5 and 8 in the HNLC regions (Fig. 4). Interestingly, *Nitrosomarinus* also accounted for a substantial, albeit lower, fraction of the AOA community at the PNM depth of the oligotrophic gyre station (Station 13) compared to the HNLC stations (Fig. 4). However, this lineage was not detected at Station 13 by *amoA* amplicon-based analysis. This discrepancy may reflect primer-associated biases inherent to amplicon sequencing. At 300 m depth, metagenomic analyses further revealed that the AOA community was predominantly composed of the WCB-AOA (Fig. 4). Metagenomic *amoA* read-mapping data are available on Zenodo (DOI: 10.5281/zenodo.20711902).

**Fig. 4.**
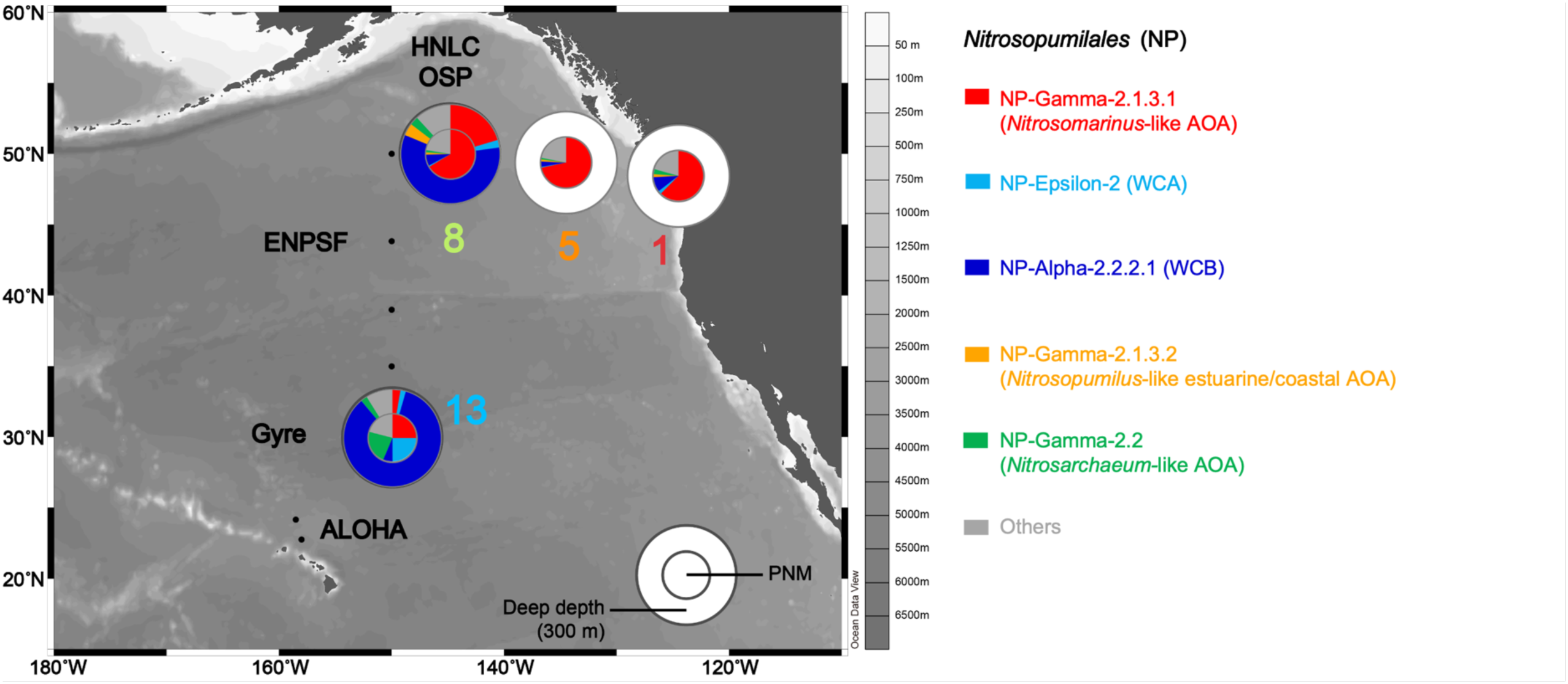
Distribution of marine AOA lineages based on metagenomic read recruitment against archaeal *amoA* genes at PNM and 300 m across coastal (Station 1), HNLC (Stations 5 and 8), and subtropical gyre (Station 13) stations. Metagenomic reads were competitively mapped against an in-house marine AOA *amoA* reference database (Zheng et al. 2024) using an E-value of ≤ 1 × e^-10^ and a sequence identity of ≥ 80%. Pie charts indicate the relative abundances of marine AOA lineages at each site and depth, with the inner ring representing the PNM and the outer ring representing 300 m. HNLC, high-nutrient low-chlorophyll; OSP, Ocean Station Papa; ENPSF, eastern North Pacific Subtropical Front; ALOHA, A Long-term Oligotrophic Habitat Assessment; PNM, primary nitrite maximum. Minor AOA sublineages were grouped as “Others” in the pie chart. Detailed relative abundances for each sublineage were available via Zenodo (DOI: 10.5281/zenodo.20711902).

### Marine AOA metagenome-assembled genomes (MAGs) analysis

To investigate the genomic capacity underlying the adaptation of pelagic *Nitrosomarinus* AOA to open-ocean environments, we reconstructed metagenome-assembled genomes (MAGs) from metagenomic datasets collected at Stations 1, 5, 8, and 13. We recovered four medium-quality marine AOA MAGs, with estimated completeness of 50−90% and contamination < 10%. Specifically, MAG_56 was recovered from the PNM at coastal Station 1, MAG_95 from the PNM at Station 5, and MAG_33 and MAG_71 from the PNM and 300 m at Station 8, respectively (Table S1). Despite the high relative abundance of AOA in marine microbial communities, the recovery of AOA MAGs from our metagenomes remains limited, likely because a substantial fraction of their genetic diversity is not captured by genome-centric approaches but instead resides in unbinned contigs. Recent studies indicate that this pattern appears to be particularly pronounced within the *Nitrosopumilaceae* (Prasoodanan et al., 2026), the family that includes *Nitrosomarinus*, *Nitrosopelagicus*, and *Nitrosopumilus*.

All four MAGs exhibited streamlined genome sizes of ∼1.29−1.57 Mbp and a low GC content ranging from 31.2% to 32.9% (Table S1), consistent with the genomic features previously reported for other marine AOA genomes (Qin et al. 2020; Zheng et al. 2024). Phylogenomic analysis placed MAG_33, MAG_56, and MAG_71 within a monophyletic clade together with *Ca*. Nitrosomarinus catalina strain SPOT01, whereas MAG_95 clustered within the *Nitrosopelagicus* AOA lineage (Supporting Information Fig. S5). A partial *amoA* gene was recovered from MAG_33, and classification against an in-house *amoA* reference database (Alves et al. 2018; Zheng et al. 2024) assigned the sequence to the NP-Gamma-2.1.3.1 sublineage, supporting its affiliation with the *Nitrosomarinus* lineage. The recovery of multiple *Nitrosomarinus* AOA MAGs from HNLC stations further confirms that this lineage is not restricted to coastal environments but is also present in open-ocean settings. The *Nitrosomarinus* lineage also includes MAGs previously recovered from waters over the continental slope adjacent to the Pearl River estuary (MAGs PRE2 10m/20m bin1) and from microbiomes associated with cold-seep sponges (MAG *Nitrosopumilus sp.* Nsub) (Supporting Information Fig. S5) (Zou et al. 2019), indicating a broader ecological distribution and adaptive potential than previously recognized (Ahlgren et al. 2017). It is worth noting that, although the *Nitrosomarinus*-like MAGs recovered from HNLC stations grouped closely with previously described *Nitrosomarinus* genomes, they formed distinct subclades (Supporting Information Fig. S5). Additional recovery of pelagic *Nitrosomarinus* genomes will be required to more fully resolve the extent of phylogenetic divergence between coastal and pelagic *Nitrosomarinus* sublineages.

Comparative genomic analysis showed that all newly recovered AOA MAGs, relative to reference genomes − *Ca*. *Nitrosomarinus catalina* SPOT01 (the only *Nitrosomarinus* culture), *Ca*. *Nitrosopelagicus brevis* CN25 (a pelagic AOA cultured representative), *Nitrosopumilus maritimus* SCM1 (a marine AOA model species), and *Nitrosopumilus piranensis* D3C (isolated from surface waters of the northern Adriatic Sea) − encode conserved metabolic pathways characteristic of marine AOA central metabolism, including ammonia oxidation, the thaumarchaeotal 3-hydroxypropionate/4-hydroxybutyrate (HP/HB) carbon fixation cycle, and vitamin cofactor biosynthesis (e.g., vitamin B_12_) (Fig. 5) (detailed gene distribution data available via Zenodo; DOI: 10.5281/zenodo.20711902). We then conducted a comparative analysis to identify genes specifically enriched in *Nitrosomarinus* and *Nitrosopelagicus* genomes but absent or rare in estuarine/coastal *Nitrosopumilus* genomes, as well as genes showing the opposite distribution, to infer genomic potentials underlying adaptation to nutrient-limited upper pelagic environments, including functions related to carbon metabolism, nutrient uptake, nutrient starvation stress responses, and protection against light inhibition in the photic zone (Fig. 5).

**Fig. 5.**
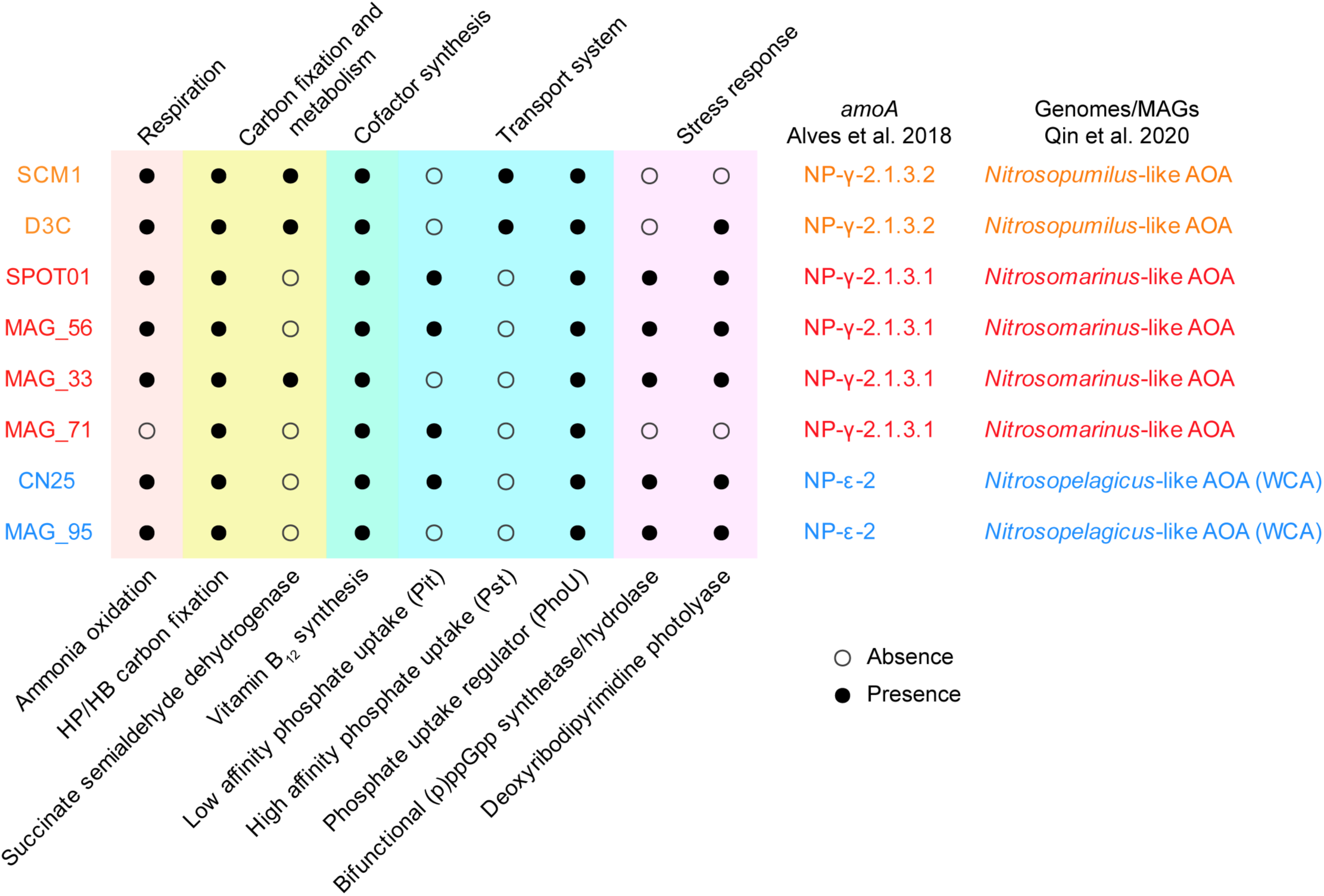
Distinctive genomic potentials among *Nitrosopumilus*, *Nitrosomarinus*, and *Nitrosopelagicus* AOA. Comparative genomic profiles of key metabolic and regulatory genes in representative marine AOA genomes, including four cultivated species (*Nitrosopumilus maritimus* SCM1, *Nitrosopumilus piranensis* D3C, *Ca*. Nitrosomarinus catalina SPOT01, and *Ca*. Nitrosopelagicus brevis CN25) and four AOA MAGs recovered in this study (MAG_33, MAG_56, MAG_71, and MAG_95). Colored blocks represent functional gene categories related to ammonia oxidation, central carbon metabolism, cofactor biosynthesis, nutrient uptake, and stress responses. Circles denote gene presence and absence. Genetic capacity for ammonia oxidation is defined by the presence of *amoABCXYZ* genes and/or the archaeal *nirK* gene. Apparent absence of certain genes in recovered MAGs may reflect incomplete genome recovery rather than true gene loss. A more comprehensive comparison of additional metabolic pathways is provided in a summary table deposited in Zenodo (DOI: 10.5281/zenodo.20711902). WCA denotes Water Column A.

Unlike *Nitrosopumilus* genomes, both *Nitrosomarinus* (SPOT01, MAG_56, and MAG_71) and *Nitrosopelagicus* (CN25 and MAG_95) lack succinate semialdehyde dehydrogenase (Fig. 5). The absence of this enzyme eliminates a direct metabolic coupling between the HP/HB cycle and the incomplete (horseshoe-type) tricarboxylic acid (TCA) cycle in AOA, potentially reducing diversion of HP/HB-derived carbon into TCA-associated pathways and favoring carbon retention within the autotrophic assimilation pathway. This genomic feature is consistent with reduced cross-pathway flux and metabolic flexibility in streamlined pelagic AOA genomes.

Two *Nitrosopumilus* species (SCM1 and D3C) encode high-affinity ABC-type phosphate transporters (PstABCS) but lack low-affinity phosphate permeases (Pit), whereas *Nitrosomarinus* and *Nitrosopelagicus* MAGs (MAG_56 and MAG_71) and reference genomes (SPOT01 and CN25) encode only low-affinity Pit permeases and lack high-affinity Pst uptake systems (Fig. 5). This distribution suggests contrasting phosphate acquisition strategies between estuarine and pelagic AOA. The presence of Pst in estuarine *Nitrosopumilus* may support persistence during episodic phosphate depletion (Li et al. 2017), whereas the prevalence of Pit in North Pacific pelagic AOA is consistent with lower-cost phosphate uptake under comparatively stable nutrient conditions. This pattern differs from that observed in extremely P-limited oceanic regions, including the western North Atlantic and the Mediterranean Sea, where high-affinity *pst* genes are enriched in pelagic AOA (Qin et al. 2020). Despite the absence of *pst* genes, *Nitrosomarinus* and *Nitrosopelagicus* genomes encode multiple copies of the phosphate uptake regulator PhoU (Fig. 5), suggesting that regulatory control of P homeostasis is retained in their streamlined genomes.

In addition, a putative bifunctional (p)ppGpp synthetase/hydrolase was exclusively detected in *Nitrosomarinus* and *Nitrosopelagicus* AOA (MAG_33, MAG_56, SPOT01, and CN25) but not in *Nitrosopumilus* AOA (SCM1 and D3C) (Fig. 5), indicating ecotype-specific strategies for regulating transcription and growth under nutrient depletion. Pelagic AOA inhabit chronically oligotrophic environments with low but relatively stable nutrient fluxes, where a reversible (p)ppGpp-mediated regulatory mechanism may enable fine-tuning of transcriptional investment without triggering full growth arrest. Beyond nutrient limitation, light inhibition represents another major environmental stress for upper pelagic AOA, as both *Nitrosomarinus* and *Nitrosopelagicus* preferentially inhabit the upper epipelagic zone (Fig. 3). We identified a putative deoxyribodipyrimidine photolyase gene in *Nitrosomarinus* AOA genomes (MAG_71 and SPOT01), previously reported in *Nitrosopelagicus* AOA (CN25) (Santoro et al. 2015), whereas this gene was absent from *Nitrosopumilus maritimus* SCM1 (Fig. 5), suggesting adaptation to photic-zone habitats where UV-induced DNA damage may occur. Together, our comparative genomic analyses highlight consistent genomic differentiation between pelagic and estuarine AOA lineages, reflecting contrasting strategies for nutrient acquisition, carbon metabolism, stress regulation, and genome maintenance across distinct marine habitats.

### Ammonia oxidation kinetics along HNLC and subtropical gyre transects

Ammonia oxidation was measured at the PNM across seven stations along two major transects in the Northeastern Pacific (Stations 3, 5, 8, 10, 13, 14, and 16) (Fig. 1). Michaelis-Menten-type kinetic characterization of Stations 5, 10, and 13 revealed consistently low *K*_s_ values, with lowest values in the oligotrophic gyre (Fig. 6) (Data available via BCO-DMO and Zenodo; DOI: 10.5281/zenodo.20711902).

**Fig. 6.**
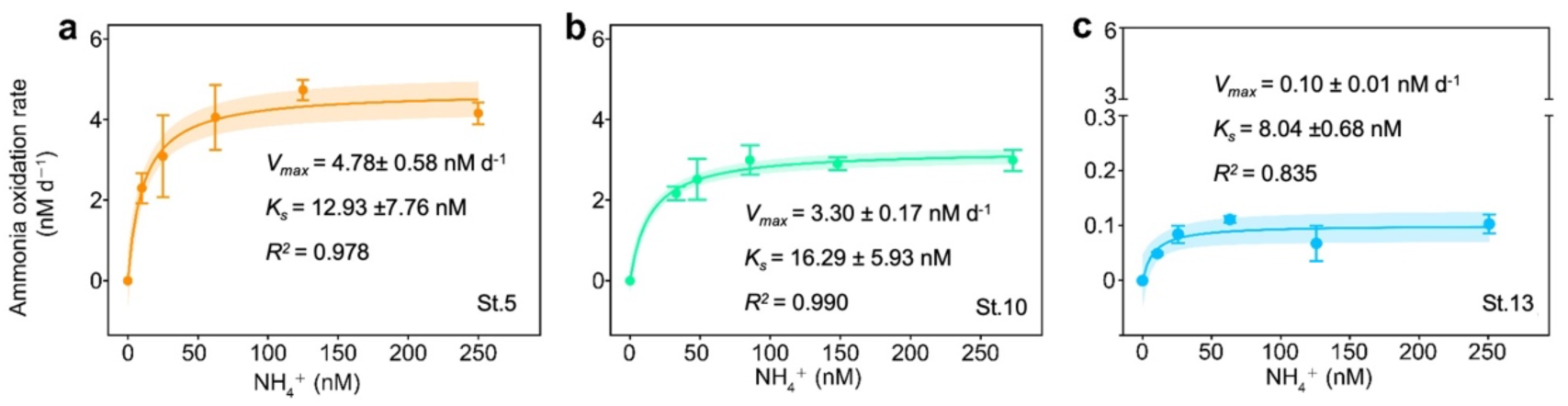
Michaelis-Menten-type kinetics of ammonia oxidation. Ammonia oxidation kinetics at the primary nitrite maximum (PNM) at Station 5 (**a**), Station 10 (**b**) and Station 13 (**c**). The x-axis shows total NH₄⁺ concentrations, defined as the sum of ambient NH_4_⁺ and added ^15^N-NH_4_⁺ tracer, and the y-axis shows corresponding ammonia oxidation rates. Solid lines represent nonlinear fits for the Michaelis-Menten equation, and shaded areas indicate the 95% confidence intervals of the fitted curves. The origin (zero NH_4_⁺ concentration and zero oxidation rate) was included as a boundary condition in the kinetic fitting, assuming no ammonia oxidation activity in the absence of substrate. Note that at average oceanic pH virtually all ammonia is in the protonated form. Also note the different y-axis scale for Station 13 (**c**).

The maximum oxidation rates (*V*_max_) at Stations 5 and 10 were 4.78 ± 0.58 (average ± SD, (n = 3)) and 3.30 ± 0.17 nM d^-1^, respectively, more than thirty-fold higher than that observed at Station 13 in the subtropical gyre (0.10 nM d^-1^). All three stations exhibited low *K*_s_ values indicative of high ammonia affinity, with *K*_s_ of 12.93 ± 7.76 and 16.29 ± 5.93 nM at Stations 5 and 10, respectively, and even lower *K*_s_ at Station 13 (8.04 ± 0.68 nM). These results highlight the extremely high substrate affinity of subtropical gyre AOA ecotypes adapted to chronically ammonia-depleted environments.

In contrast, no clear Michaelis-Menten-type kinetic responses were observed at Station 3, Ocean Station Papa (OSP, Station 8), or at other tested oligotrophic gyre stations (Stations 14 and 16) (Supporting Information Fig. S6). At these stations, ammonia oxidation rates did not increase monotonically with substrate addition; instead, rates either showed a transient increase at low ammonia concentrations followed by a decline or decreased continuously with increasing ammonia concentration up to the highest level tested (250 nM) (Supporting Information Fig. S6).

### Effects of copper concentrations on ammonia oxidation rates

To test whether copper limits ammonia oxidation in the ocean, we combined ^15^N-NH_4_^+^ oxidation rate measurements with copper amendment experiments (1 nM CuSO_4_) at Station 3 (coastal), Station 8 (OSP), and Station 15 (Station ALOHA) using trace metal-clean techniques (Fig. 1, 7). To place the amendment experiments in the context of ambient copper availability, we also determined high-resolution depth profiles of total copper at Stations 3 and 8 from the surface to 150 m, encompassing both the DCM and PNM. These profiles revealed a pronounced decline in copper concentrations from the surface, followed by a modest subsurface increase and a subsequent decrease toward 150 m (Supporting Information Fig. S7). This vertical structure indicates a subsurface copper minimum that likely reflects strong biological demand, coinciding with depths where marine AOA abundance increased sharply (Fig. 2g) (Data available via BCO-DMO and Zenodo; DOI: 10.5281/zenodo.20711902).

Based on the overlap between the primary copper minimum and elevated AOA abundance, copper amendment experiments were conducted at targeted depths: the PNM (60 m) and 80 m at Station 3; a depth between the DCM and PNM (60 m), the PNM (80 m), and 150 m at Station 8, and the PNM (110 m) and 150 m at Station 15. At the PNM at Station 3 and at the depth between DCM and PNM at Station 8 − both located within or adjacent to the primary copper minimum − copper addition significantly stimulated ammonia oxidation rates, with mean increases of 2.1- and 7.2-fold relative to control treatments, respectively (unpaired t-test, *p* < 0.05) (Fig. 7a, b). Similarly, at Station 15, copper amendment at 150 m significantly enhanced ammonia oxidation rates, indicating copper limitation in the oligotrophic subtropical gyre (unpaired t-test, *p* < 0.05) (Fig. 7c). However, no significant enhancement was observed in several samples following copper amendment, and in one incubation ammonia oxidation rates were even lower than in control treatment (Supporting Information Fig. S8). Overall, these results indicate depth- and station-specific copper limitation of ammonia oxidation.

**Fig. 7.**
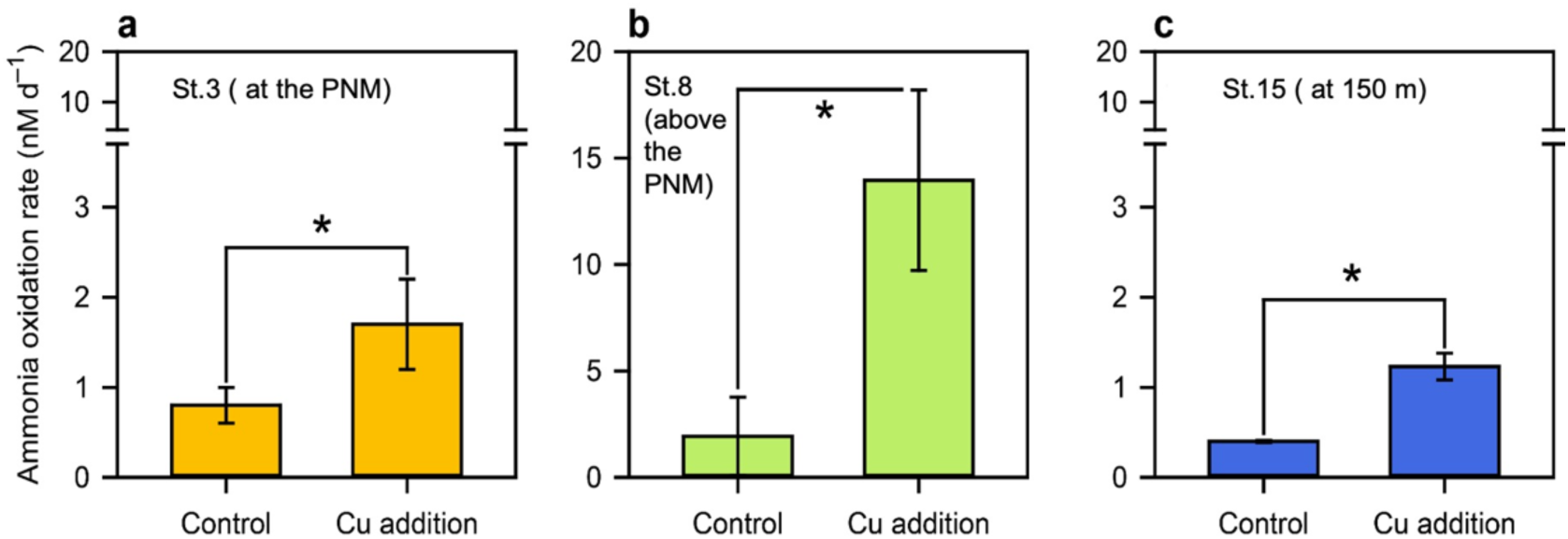
Effects of copper amendment on ammonia oxidation rates. Changes in ammonia oxidation rates following copper addition (1 nM) at the PNM (60 m) at Station 3 (**a**), between DCM and PNM at Station 8 (60 m) (**b**), and at 150 m at Station 15 (**c**). Columns represent mean ammonia oxidation rates, with error bars indicating standard deviations. ‘*’ indicates significant difference (*t*-test, *p* < 0.05).

## Discussion

Marine AOA constitute one of the most abundant and biogeochemically significant microbial groups in the global ocean, exerting central control over the transformation of fixed nitrogen species and actively contributing to dark carbon fixation (Karner et al. 2001; Martens-Habbena et al. 2015; Santoro et al. 2019; Zhang et al. 2020; Tang et al. 2023; Bayer et al. 2025). Although united by a shared physiology of chemoautotrophic growth on ammonia, marine AOA encompass multiple phylogenetically distinct genotypes with extensive genomic diversity, exhibiting divergent adaptations across a wide range of marine environments spanning gradients of depth and (micro)nutrient availability (Wang et al. 2019; Qin et al. 2020, 2026; Zhong et al. 2020; Kerou et al. 2021; Zheng et al. 2024). This tremendous diversity underscores the need for a robust and ecologically meaningful framework for defining major AOA ecotypes in the ocean, which are essential for linking microbial diversity to ecosystem function and for improving predictive models of marine nitrogen cycling. In this study, we integrated amplicon sequencing, metagenomics, comparative genomics, lipid biomarker analysis, rate measurements, N_2_O measurements, kinetic assays, and trace-metal amendment experiments to rigorously characterize the phylogenetic boundaries, ecological distinctness, environmental regulation, and associated genomic and physiological adaptations of major marine AOA ecotypes in the upper ocean (surface to 300 m) across two major transects in the Northeastern Pacific.

We provide multiple lines of evidence from *amoA*-based amplicon sequencing, metagenomic read recruitment, and MAG-based phylogenomic and comparative genomic analyses, demonstrating that *Nitrosomarinus* represents a major marine AOA ecotype in the epipelagic open ocean. This finding challenges the prevailing paradigm that *Nitrosopelagicus* is the only dominant pelagic AOA ecotype in the shallow open ocean and that *Nitrosomarinus* is restricted to coastal waters (Francis et al. 2005; Santoro et al. 2015; Ahlgren et al. 2017; Qin et al. 2020). Although *Nitrosomarinus* is phylogenetically closely related to estuarine *Nitrosopumilus* AOA, these lineages clearly occupy distinct marine habitats and ecological niches, highlighting that close phylogenetic relationship alone is insufficient to define ecologically meaningful AOA ecotypes. This pattern is not entirely surprising, given that another *Nitrosopumilus*-related lineage has been shown to be highly abundant in the hadopelagic ocean (Qin et al. 2020), indicating that members of the family *Nitrosopumilaceae* have repeatedly and independently expanded into diverse marine habitats. Together, these findings suggest that *Nitrosopumilaceae* AOA exhibit exceptional ecological plasticity and a strong capacity for habitat expansion spanning estuarine and coastal regions, as well as epipelagic and hadopelagic oceans, potentially reflecting accelerated evolutionary diversification relative to other basal AOA lineages (Yang et al. 2021). It is worth noting that, based on the currently available *Nitrosomarinus* genomes obtained from open ocean and coastal waters, phylogenetic analysis indicates that pelagic and coastal *Nitrosomarinus* form a monophyletic group. However, as additional genomes become available, it remains to be determined whether oceanic and coastal *Nitrosomarinus* represent a single ecotype with broad habitat tolerance or comprise phylogenetically and ecologically distinct sub-ecotypes.

Our comparative genomic analysis indicated that, in contrast to estuarine *Nitrosopumilus*, *Nitrosomarinus* and *Nitrosopelagicus* have convergently evolved streamlined metabolic and regulatory genomic architectures that integrate carbon conservation, energy-efficient nutrient uptake, stress-responsive transcriptional control, and enhanced genome maintenance against UV damage, supporting sustained activity in low-energy upper pelagic environments. Similar patterns of convergent evolution have also been documented between phylogenetically distinct WCB AOA and *Nitrosopumilus*-like hadopelagic AOA coexisting in the deep ocean (Qin et al. 2020). Despite their distant evolutionary relationships, these lineages share conserved genomic capacities for high-affinity ammonia uptake and the presence of V-type ATPases, traits that have been proposed to facilitate their adaptations to low-nutrient, high pressure deep-sea environments (Wang et al. 2019; Qin et al. 2020). Together, these findings indicate that the diversification of globally abundant marine AOA is shaped not solely by phylogenetic inheritance, but also by repeated, environmental-driven selection acting on genome architecture likely through gene gain, gene loss, and pathway retention. Such habitat-specific genomic remodeling has enabled distinct AOA lineages to independently converge to similar functional solutions across phylogenetically distinct lineages and contrasting marine environments, highlighting the central role of environmental filtering in structuring AOA ecotypes across the ocean.

In addition, our results indicate that marine AOA have followed multiple evolutionary trajectories to colonize the open ocean. Together with the previously identified *Nitrosomirus* lineage (Zheng et al. 2024), which represents a rare yet widely distributed oceanic AOA, our findings further challenge a simplified framework that assumes a unidirectional evolutionary transition from the deep ocean to surface waters (Ren et al. 2019; Yang et al. 2021). Future molecular dating and phylogenomic analyses will be required to disentangle alternative evolutionary pathways, including vertical habitat expansion along the water column (i.e., deep-to-shallow transitions from WCB to *Nitrosopelagicus*) and horizontal expansion across oceanic provinces. Such horizontal expansions may involve colonization from estuarine/coastal and slope waters (i.e., waters over the continental slope) into the epipelagic open ocean, or conversely, secondary diversification from pelagic *Nitrosomarinus* into coastal and continental slope environments.

High-resolution depth-resolved analyses of AOA community structure indicate that *Nitrosomarinus* AOA preferentially inhabit high-latitude Pacific HNLC waters, where they are particularly abundant near the PNM, while occurring at lower relative abundances in the epipelagic zone of the low-latitude subtropical gyre in the Northeastern Pacific. Consistent with this pattern, our previous global biogeographic analysis based on the *Tara* Oceans metagenomic database also revealed elevated relative abundances of *Nitrosomarinus* in shallow waters of the high-latitude Atlantic Ocean (Stations T149 and T152) and Southern Ocean (Station T085) (Qin et al. 2020). Similar distribution patterns have also been reported in other *Tara* Oceans-based studies; however, these analyses classified AOA into broader clades (e.g., SCM-1 like or NP-Gamma) and did not resolve the finer ecotype-level differentiation between *Nitrosomarinus* (NP-Gamma-2.1.3.1) and *Nitrosopumilus* (Cheung et al. 2019). Together, these observations suggest that *Nitrosomarinus* may represent a high-latitude-adapted pelagic AOA ecotype in the upper epipelagic ocean. Nevertheless, broader field investigations across latitudinal gradients will be essential to fully resolve the global distribution and ecological niche of *Nitrosomarinus* in the open ocean.

We compared ammonia oxidation kinetics and environmental controls at the PNM between HNLC and subtropical gyre regions in the Northeastern Pacific to assess niche differentiation and biogeochemical contributions among major marine AOA ecotypes. In the HNLC PNM, *Nitrosomarinus* co-occurred with *Nitrosopelagicus* as major components of marine AOA communities, whereas the subtropical gyre PNM was dominated by *Nitrosopelagicus*. This contrast in ecotype composition provides a natural framework for examining functional niche differentiation between HNLC and oligotrophic gyre AOA natural assemblages. Although marine AOA communities from both regions exhibited low *K*_s_ values indicative of high ammonia affinity, gyre communities displayed exceptionally low, sub-10 nM *K*_s_ values, lower than those reported for a wide range of marine environments, including the Sargasso Sea (65 ± 41 nM) (Newell et al. 2013), Hood Canal (98 ± 14 nM) (Horak et al. 2013), Eastern Tropical South Pacific (27.2 ± 4.4 nM) (Peng et al. 2016), South China Sea (49.1 – 167.6 nM) (Wan et al. 2018), Western North Pacific (16 – 247 nM) (Xu et al. 2019; Zhang et al. 2020; Liu et al. 2023), and Southern Ocean (28 – 137 nM) (Mdutyana et al. 2022). Similar sub-10 nM *K*_s_ values have also been reported for the Northwestern Pacific subtropical gyre (Liu et al. 2023), supporting that *Nitrosopelagicus*-dominated gyre communities are characterized by extremely high ammonia affinity. This unique kinetic trait may be facilitated by efficient ammonium binding and channeling associated with AOA S-layer (Von et al. 2024; Li et al., 2018) and is likely strongly selected under chronically nutrient-depleted conditions (Qin et al. 2024), conferring a clear ecological advantage that supports the dominance of the *Nitrosopelagicus* ecotype in oligotrophic gyres.

Beyond ammonia oxidation kinetics, N_2_O isotopic signatures further distinguish the HNLC and subtropic gyre regions. Overall, the δ^18^O and site preference (SP) values of N_2_O across the depth profiles fell within the range reported for oxygenated waters in diverse oceanic regions worldwide (Supporting Information Fig. S3) and were distinct from the strongly elevated isotopic signatures typically associated with N_2_O consumption in oxygen-deficient waters (Toyoda et al. 2019; Gluschankoff et al. 2025). N_2_O produced in the upper ∼150 m of the water column exhibited δ^18^O and SP values more similar to those expected from AOA than those observed in deeper waters. Below 150 m depth, where ammonia oxidation rates declined in the HNLC region, but active ammonia oxidation persisted in the subtropical gyre, N_2_O isotopic signatures diverged between the two regions, with SP and δ^18^O increasing in HNLC stations and decreasing in the subtropical gyre. This divergence in both δ^18^O and SP may reflect the combined influence of multiple N_2_O production pathways, with varying relative contributions from nitrification- and denitrification-related processes integrated over broader space and time scales in the HNLC and subtropical gyre regions.

For the first time, our field-based copper amendment experiments provide direct evidence that Cu can limit ammonia oxidation across contrasting oceanic regions, which was previously implicated by the high Cu requirement of the cultured model AOA species *Nitrosopumilus maritimus* (Amin et al. 2013) and the suppression of marine ammonia oxidation rates upon the addition of the metal chelator TETA (Santoro et al. 2017). Copper limitation is mechanistically consistent with the copper-centric respiratory system conserved across marine AOA lineages. All currently available marine AOA genomes encode ammonia monooxygenase, multiple multicopper oxidases, and numerous small blue copper proteins (Walker et al. 2010; Santoro et al. 2015; Ahlgren et al. 2017; Qin et al. 2020; Kerou et al. 2021; Zheng et al. 2024), suggesting a universally high cellular demand for copper regardless of ecotype. Consistently, we observed Cu limitation of ammonia oxidation across both HNLC and subtropical gyre regions, despite large contrasts in nutrient regimes.

However, responses to copper addition were depth- and station-specific. For some incubations, copper amendment produced no significant stimulation or even reduced ammonia oxidation rates. These patterns likely reflect relief from Cu limitation at higher ambient Cu concentrations, but also point to possible widespread co-limitation by other essential nutrients and trace metals. In incubations where Cu addition reduced ammonia oxidation, elevated Cu concentrations may also have exerted inhibitory effects on marine AOA populations adapted to low trace-metal conditions. Iron co-limitation is particularly plausible, as ferredoxins are among the most highly expressed transcripts and proteins in both marine AOA cultures and natural populations (Hollibaugh et al. 2011; Williams et al. 2012; Santoro et al. 2015; Qin et al. 2018; Shafiee et al. 2021; Qin et al., 2026), and *N. maritimus* exhibits exceptionally high Fe demands (Shafiee et al. 2019; Qin et al., 2026). Iron limitation of phytoplankton is well documented in HNLC regions and is also common in oligotrophic gyres, where both Fe and macronutrients are chronically scarce (Browning and Moore, 2023). Additional co-limitation may involve phosphorus, as both *Nitrosopelagicus* and *Nitrosomarinus* MAGs from HNLC and gyre regions lack high-affinity phosphate transporters.

The non-Michaelis-Menten-type responses observed in our kinetic experiments further support the view that ammonia availability alone does not determine ammonia oxidation under all environmental conditions. At OSP and several gyre stations, ammonia addition did not consistently stimulate ammonia oxidation, and in some cases, suppressed rates at higher substrate concentrations. Similar responses have been reported in the western Pacific and Southern Ocean (Hollibaugh et al. 2023; Wan et al. 2024). One possible explanation is that increased substrate supply without concurrent availability of Cu and/or Fe may instead favor competing phytoplankton and heterotrophs with lower trace-metal demands. Alternatively, in the subtropical gyre, rate suppression at higher ammonia concentrations may reflect the sensitivity of extremely high-affinity AOA populations to elevated substrate levels, consistent with their adaptation to persistently low ambient ammonia concentrations. However, the occurrence of clear Michaelis-Menten-type responses at nearby stations, including Station 13, indicates that these responses are context dependent and may vary with community composition, resource availability, and the physiological state of *in situ* AOA populations. Together, our observations highlight that ammonia oxidation in the ocean is regulated by interacting limitations of multiple nutrients and micronutrients rather than by single-factor control. Future studies examining the interactive effects of copper, iron, phosphorus, and ammonia availability will be essential for predicting marine AOA activity and nitrification processes in a changing ocean.

In summary, by integrating depth-resolved amplicon sequencing and metagenomic analyses, ^15^N-based ammonia oxidation rate and kinetic measurements, and trace-metal clean copper amendment incubation experiments, we provide a comprehensive genomic and ecophysiological framework for major marine AOA ecotypes across two Northeastern Pacific transects spanning coastal waters, an HNLC region, and the oligotrophic gyre. Our data demonstrate that *Nitrosomarinus*, previously regarded as a coastal ecotype, is also a prominent component of upper epipelagic AOA communities in the open ocean, especially near the PNM in high-latitude regions, thereby revising the current framework that *Nitrosopelagicus* is the sole dominant pelagic ecotype in the shallow open ocean. Comparative genomics further indicates that pelagic *Nitrosomarinus* and *Nitrosopelagicus* share streamlined metabolic and regulatory features suited to low-energy upper-ocean environments. Consistent with strong oligotrophic adaptation, community-level kinetic analyses reveal uniformly high ammonia affinity across the tested regions, with exceptionally low, sub-10 nM *K*_s_ values in *Nitrosopelagicus*-dominated gyre communities, supporting a key physiological advantage under chronic substrate scarcity. Notably, our trace-metal clean incubation experiments provide the first field-based direct evidence that copper can limit marine ammonia oxidation across different oceanic provinces. At the same time, the depth- and station-specific responses to copper and ammonia amendments argue against a single-factor limitation model and instead implicate interactive limitation, plausibly involving iron and phosphorus in addition to copper and ammonia supply.

Our finding that *Nitrosomarinus* and *Nitrosopelagicus* can co-occur in the upper epipelagic suggests dynamic competition and interaction between two major shallow-ocean AOA ecotypes under shared resource constraints. Consistently, an enrichment culture initially dominated by *Nitrosopelagicus* shifted toward dominance by *Ca*. *Nitrosomarinus catalina* SPOT01 during repeated transfers in SPOT seawater filtrate (Ahlgren et al. 2017), suggesting that subtle differences in nutrient and/or trace-metal dependencies can restructure ecotype dominance over time. The preferential occurrence of *Nitrosomarinus* between the DCM and PNM places this ecotype in close association with phytoplankton and active zones of nitrogen remineralization. Future co-culture experiments between *Nitrosomarinus* and phytoplankton will be essential to resolve their possible metabolic interactions under controlled nutrient and micronutrient regimes, including the coupling between N regeneration and subsequent N oxidation, whereby phytoplankton-associated ammonia release may fuel ammonia oxidation, as well as potential cobalamin-mediated interdependencies in which *Nitrosomarinus* may supply vitamin B_12_ to phytoplankton (Heal et al. 2017).

In addition, ongoing ocean change is likely to impact the trace-metal limitation observed in this study. Ocean warming has been shown to reduce iron demand in marine nitrogen fixers by enhancing their iron use efficiency (Jiang et al. 2018; Yang et al. 2021; Mansour et al. 2026). Likewise, our recent studies demonstrate that warming substantially increase iron use efficiency in marine AOA (Qin et al. 2026). Ocean acidification is expected to modify trace-metal speciation and organic complexation capacity (Stockdale et al. 2016), potentially altering the bioavailability of copper and iron that underpin archaeal ammonia oxidation. Moreover, the continued expansion of oxygen minimum zones may impose additional constraints on the aerobic metabolism of marine AOA, with important implications of copper- and iron-dependent electron transfer and respiratory processes. Together, these interacting drivers underscore the need to consider trace-metal regulation of marine nitrification within the broader context of climate-driven ocean change.

## Acknowledgments

We would like to extend thanks to the captain and crew of the *R/V Kilo Moana* KM1314. We also thank Alexandra Wied for assistance with lipid extraction and analysis, Natalie Kellogg for assistance with qPCR analysis, David French for assistance with cruise sample collection and analysis, and Matt Forbes for technical support with N_2_O isotope measurements. In addition, we acknowledge Alex Nelson, Willow Coyote-Maestas, and Kevin Simans for their contributions to ammonia oxidation rate measurements, sample collection for lipids and qPCR analyses, and trace metal sampling during the cruise, respectively. This work was supported by the National Key Research and Development Program of China (2023YFC3108600). This work was also funded by U.S. National Science Foundation grant OCE-2610907 to WQ, Dimensions of Biodiversity Program OCE-1046017 to DAS, AEI, AHD, JWM, and EVA, and OCE 2336534 to DAH., F-XF., and SGJ. In addition, this work was funded by the Simons Foundation Early Career Investigator in Aquatic Microbial Ecology and Evolution Award (SFI-LS-ECIAMEE-00013053 to WQ) as well as University of Illinois Urbana-Champaign and University of Oklahoma startup funds to WQ. XS acknowledges support from the University of Pennsylvania.

## Data availability statement

All data generated or analyzed during this study are included in this published article and its supplementary information files. Data for the cruise can be accessed through BCO-DMO accession numbers 539724, 539810, and 672310. The cruise metadata, metagenomic *amoA* gene read-mapping datasets used to estimate the relative abundances of different AOA sublineages, and comparative genomic gene inventories of the newly recovered AOA MAGs have also been deposited in Zenodo under DOI: 10.5281/zenodo.20711902 (Shen et al. 2026). The *amoA* amplicon and metagenomic sequence data generated in this study have been deposited in the NCBI Sequence Read Archive (SRA) under BioProject accession no. PRJNA1424662 and PRJNA1414456, respectively.

