## Supplementary material for "*Nitrosomarinus* as a Major Ammonia-oxidizing Archaeal Ecotype in the Open Ocean": SI text, figures, and tables

9. Department of Earth System Science & Oceans Department, Stanford University, Stanford, CA, USA
10. Department of Civil and Environmental Engineering, University of Washington, Seattle, WA, USA
11. Center for Genomics and System Biology, New York University Abu Dhabi, Abu Dhabi, United Arab Emirate
12. Pacific Northwest National Laboratory, Richland, WA, USA
13. Earth and Ocean Sciences, School of Natural Sciences and Ryan Institute, University of Galway, Galway, Ireland.
14. Department of Biology, Clark University, Worcester, MA, USA
15. Research Centre of Ecology & Environment for Coastal Area and Deep Sea, Southern Marine Science and Engineering Guangdong Laboratory (Guangzhou), Guangzhou, China
16. Department of Earth Sciences, University of Southern California, Los Angeles, CA, USA
17. State Key Laboratory of Marine Environmental Science, College of the Environment and Ecology, Xiamen University, Xiamen, Fujian, China
18. These authors contributed equally

*Corresponding author: David A. Stahl: dastahl@uw.edu ; Yue Zheng: yzheng@xmu.edu.cn; Wei Qin: weiqin@illinois.edu .


Contents of this file:

Supplementary Text

Supplementary Figures: 1–8

Supplementary Table: 1

References

### Supplementary Results and Discussion

The $TEX_{86}$ (TetraEther indeX of lipids with 86 carbon atoms) is an archaeal lipid-based proxy widely used to reconstruct paleo-ocean surface temperatures (Schouten et al. 2002). We found that the vertical distribution of $TEX_{86}$-derived temperatures exhibited contrasting patterns between the HNLC and oligotrophic gyre stations. At the HNLC stations (Stations 5 and 8), minimum $TEX_{86}$-derived temperatures generally coincided with depths of maximum ammonia oxidation rates (Fig. 1b, d, f, h), consistent with observations in the South Atlantic Ocean and supporting the notion that ammonia oxidation activity exerts strong control over GDGT cyclization and the $TEX_{86}$ signal (Hurley et al. 2018). In contrast, this depth coincidence was not observed at the oligotrophic subtropical gyre station (Station 13; Fig. 1j, l), where $TEX_{86}$-derived temperatures remained relatively elevated across depths despite substantial variation in ammonia oxidation rates.

The apparent decoupling between ammonia oxidation activity and $TEX_{86}$ signals at Station 13 suggests that GDGT cyclization in oligotrophic gyre AOA communities may be regulated by factors other than instantaneous ammonia oxidation rates. These may include differences in physiological regulation of GDGT cyclization, shifts in AOA community composition, altered lipid export processes, or additional environmental variables that affect GDGT lipid composition and $TEX_{86}$-derived temperature estimates (Qin et al. 2015; Elling et al. 2015; Hurley et al. 2018). In the *Nitrosopelagicus*-dominated gyre assemblages, chronic energy limitation may also favor persistently tightly packed membranes that minimize energetic losses associated with ion leakage (Valentine 2007), potentially contributing to relatively high GDGT ring cyclization irrespective of variation in ammonia oxidation activity.

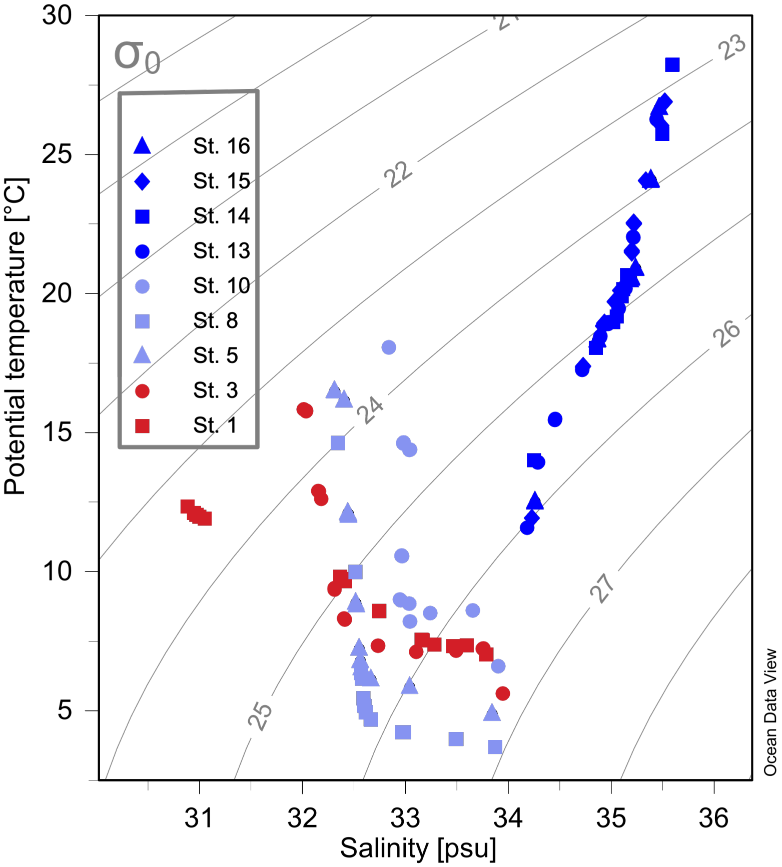


**Fig. S1. TS diagram.** Temperature and salinity data from surface to 300 m depth at each station. Colored symbols represent samples collected from coastal (red), HNLC (violet), and subtropical gyre (blue) stations along the two transects. Potential density anomaly ($\sigma_o$) isopycnals (grey contours, values 21–25) are overlaid.

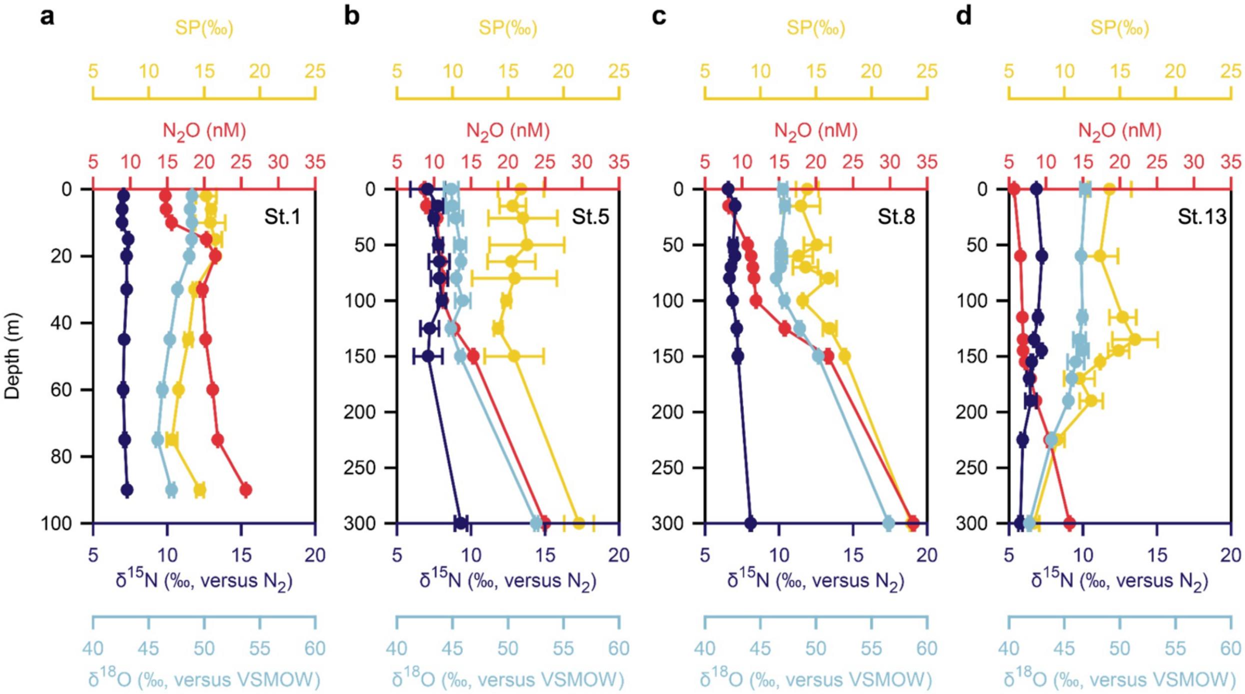


**Fig. S2. Depth profiles of $N_2O$ concentration and isotopic composition at Stations 1 (a), 5 (b), 8 (c), and 13 (d).** Error bars represent the standard deviation of triplicate measurements. SP (site preference; %) = $\delta^{15}N^{\alpha} - \delta^{15}N^{\beta}$. VSMOW, Vienna Standard Mean Ocean Water.

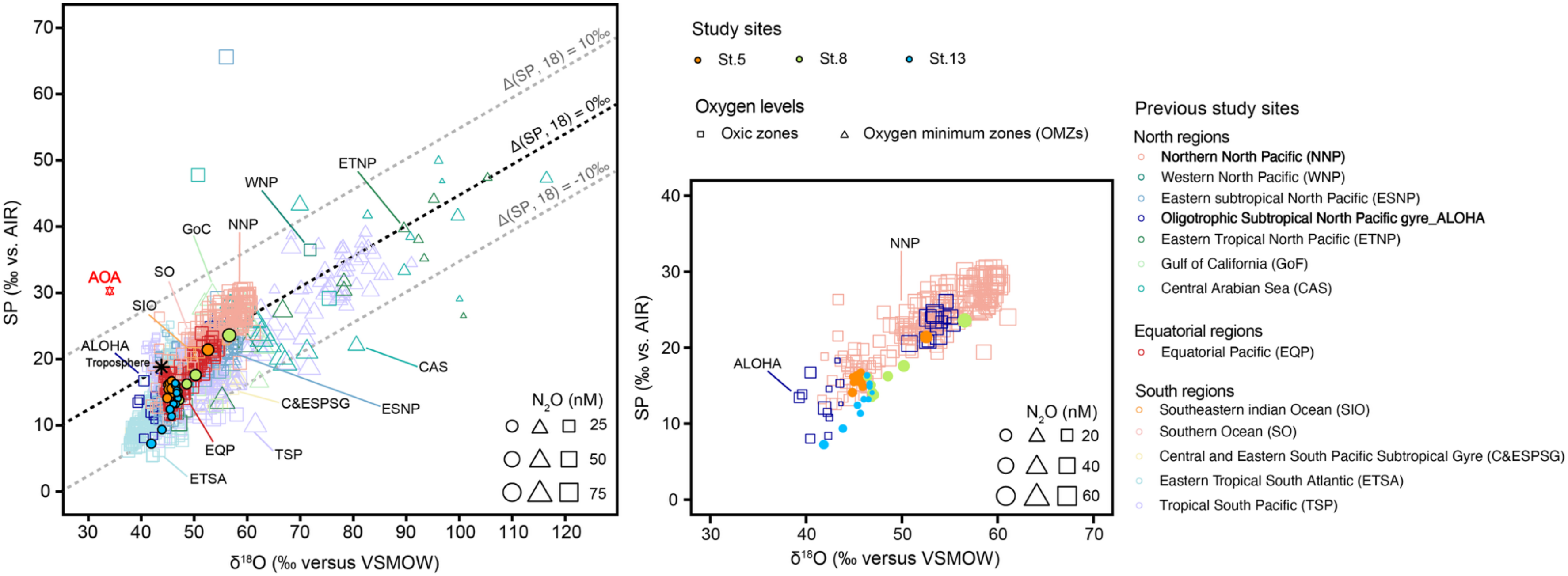


**Fig. S3. Dual-isotope signatures of marine $N_2O$ in this study (Stations 5, 8, 13) and in the global ocean.** Relationship between SP and $\delta^{18}O$-$N_2O$ for seawater samples collected at Stations 5 (orange), 8 (green), and 13 (blue) along the Northeastern Pacific transects (circles), overlaid on previously reported marine $N_2O$ isotope datasets spanning oxic water (squares) and oxygen minimum zones (OMZs) (triangles) from multiple oceanic regions (Yamagishi et al. 2005; Charpentier et al. 2007; Farías et al. 2009; Fujii et al. 2013; Breider et al. 2015; Yamagishi et al. 2007; Kelly et al. 2021; Toyoda et al. 2021;Bourbonnais et al. 2023). Symbol size denotes $N_2O$ concentration (nM). Dashed lines represent contours of constant Δ(SP, 18): +10‰ (upper dashed line), 0‰ (middle dashed line), −10‰ (lower dashed line). Marine AOA culture-based $N_2O$ isotopomer signatures are highlighted in red (Santoro et al. 2011). Right panel: Zoomed-in view of the Northeastern Pacific region, highlighting $N_2O$ isotope data from this study together with previously reported measurements from nearby oceanic provinces.

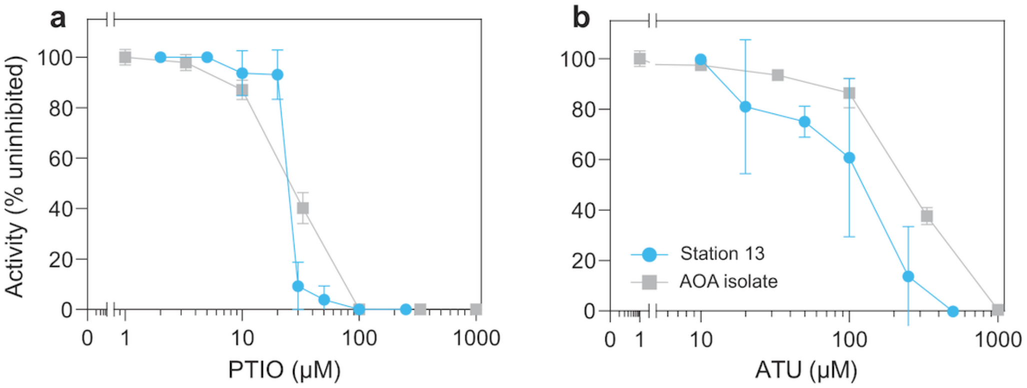


**Fig. S4. Differential inhibition of ammonia oxidation by PTIO and ATU in a natural ammonia-oxidizing community from the subtropical gyre.** Responses of natural ammonia-oxidizing communities at the PNM of Station 13 (blue) to increasing concentrations of PTIO (**a**) and ATU (**b**). Ammonia oxidation activity was quantified as nitrite production following 24 h dark incubations at *in situ* temperatures and is expressed relative to the corresponding no-inhibitor controls. Error bars represent the standard deviation of triplicate incubations. The response curves of the marine AOA isolate *Nitrosopumilus cobalaminigenes* strain HCA1 are shown as a reference (gray) for comparison with natural communities. PTIO, 2-phenyl-4,4,5,5,-tetramethylimidazoline-1-oxyl-3-oxide; ATU, allylthiourea.

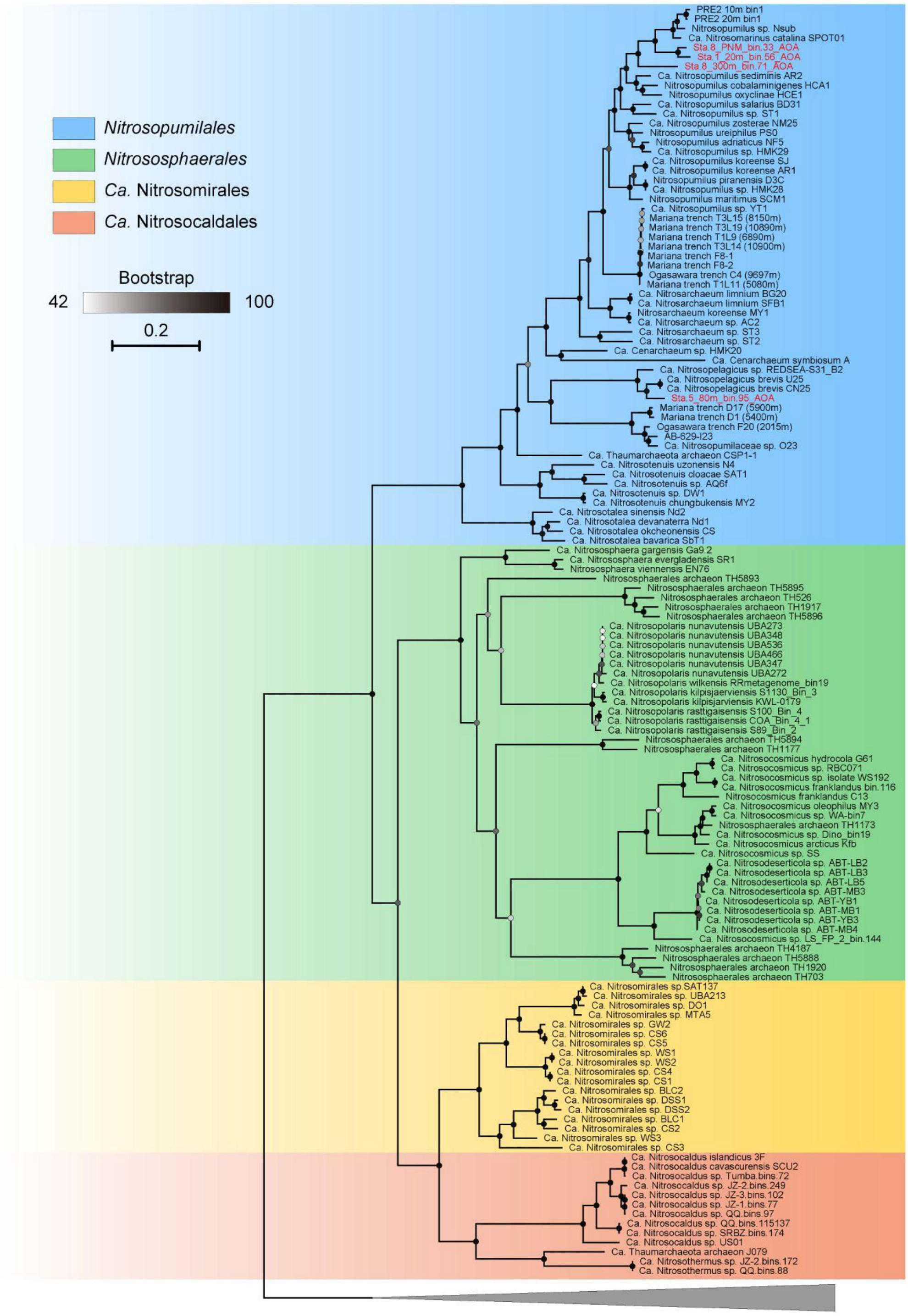


**Fig. S5. Phylogenomic relationships between marine AOA MAGs recovered in this study from the Northeastern Pacific and other AOA lineages.** Phylogenomic placement of AOA species and MAGs affiliated with the orders *Nitrosopumilales*

(blue shading), *Nitososphaerales* (green shading), *Ca*. *Nitrosomirales* (yellow shading), and *Ca*. *Nitrosocaldales* (orange shading), inferred from concatenated sequences of 70 conserved single-copy core genes. Non-ammonia-oxidizing thaumarchaeotal genomes were used as outgroups (gray triangle). MAGs in red font were retrieved in our study. The phylogenomic tree was constructed using the protein mixture model UL3 (three-matrix model); confidence values were provided based on 1,000 bootstrap replicates. Bins.33, 56, 71, and 95 shown on the tree correspond to AOA MAGs 33, 56, 71, and 95 recovered in this study (basic genomic information is provided in Table S1). A partial *amoA* sequence recovered in MAG 33 confirmed it affiliation with the *Nitrosomarinus amoA* lineage NP-Gamma-2.1.3.1.

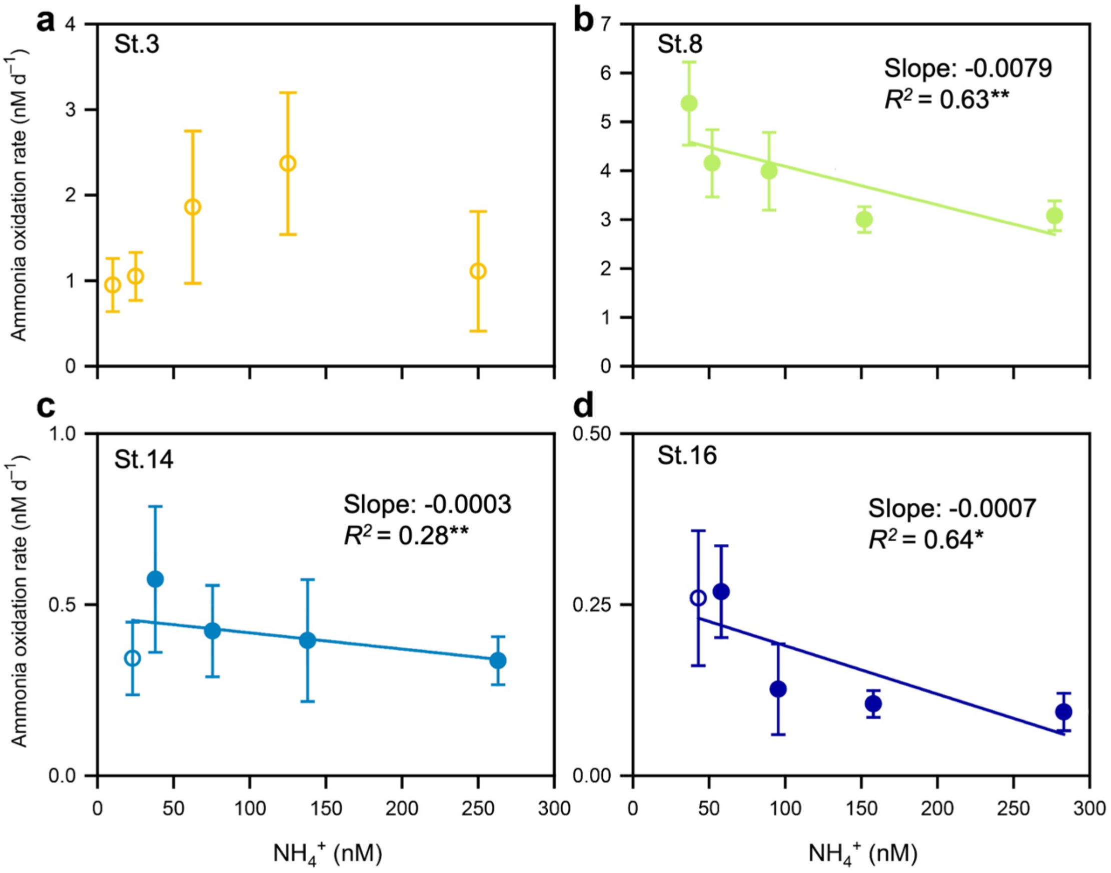


**Fig. S6. Ammonia oxidation kinetics in response to ammonia amendments at Stations 3 (a), 8 (Ocean Station Papa, b), 14 (c), and 16 (d).** The x-axis represents $NH_4^+$ concentrations, and the y-axis represents corresponding ammonia oxidation rates. Solid lines represent linear regression fits applied to the filled symbols in panels **b**, **c**, and **d**. *, $p < 0.05$; **, $p < 0.01$.

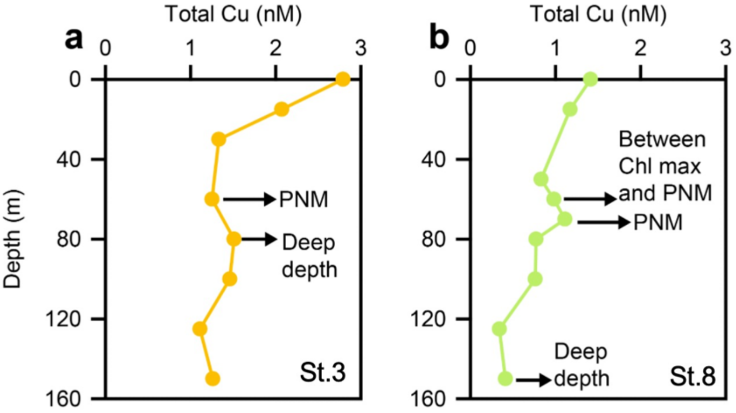


**Fig. S7. Depth profiles of total copper concentrations in the upper 150 m of the water column at Stations 3 (a) and 8 (Ocean Station Papa) (b).** Arrows indicate the depths at which copper amendment experiments were conducted, with corresponding experimental results shown in Fig. 7 and S8. Chl, chlorophyll; PNM, primary nitrite maximum.

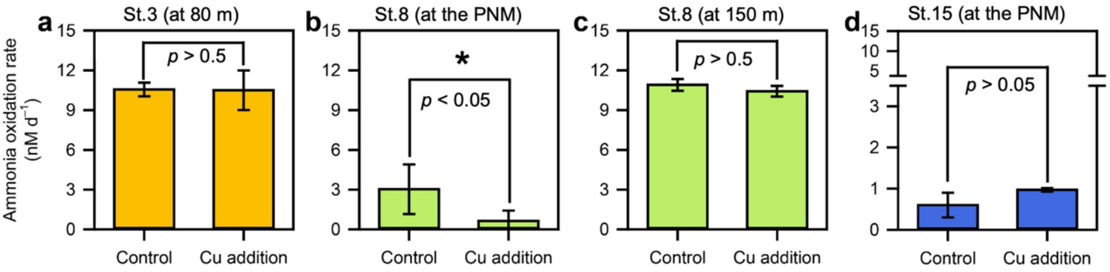


**Fig. S8. Limited or negative effects of copper amendment on ammonia oxidation rates.** Ammonia oxidation rates measured following copper addition (1 nM) at Station 3 at 80 m (**a**), Station 8 at the PNM (70 m) (**b**), Station 8 at 150 m (**c**), and Station 15 at the PNM (110 m) (**d**). Bars represent mean ammonia oxidation rates, with error bars indicating standard deviations from three independent incubations. *, $p < 0.05$.

**Table S1.** Completeness, contamination, GC, N50, and size of AOA metagenome-assembled genomes (MAGs) obtained in this study.

| AOA MAG | Recovered station and depth | Phylogenetic affiliation | Completeness (%) | Contamination (%) | Coding Density | Contig N50 | Genome Size | Genome Size Normalized* | GC Content | Total Coding Sequences |
| --- | --- | --- | --- | --- | --- | --- | --- | --- | --- | --- |
| MAG_56 | Station 1 at 20 m | *Nitrosomarinus* | 61.36 | 7.18 | 0.899 | 6631 | 0.88 Mbp | 1.33 Mbp | 0.33 | 1251 |
| MAG_95 | Station 5 at 80 m | *Nitrosopelagicus* | 70 | 10.06 | 0.933 | 14981 | 1.00 Mbp | 1.29 Mbp | 0.33 | 1278 |
| MAG_33 | Station 8 at 125 m | *Nitrosomarinus* | 60.67 | 8.79 | 0.899 | 3837 | 1.05 Mbp | 1.57 Mbp | 0.32 | 1527 |
| MAG_71 | Station 8 at 300 m | *Nitrosomarinus* | 51.36 | 6.8 | 0.926 | 5116 | 0.73 Mbp | 1.32 Mbp | 0.31 | 994 |

*Genome size was normalized by genome completeness.

**References：**


1. Bourbonnais, A., Chang, B. X., Sonnerup, R. E., Doney, S. C., & Altabet, M. A. (2023). Marine $N_2O$ cycling from high spatial resolution concentration, stable isotopic and isotopomer measurements along a meridional transect in the eastern Pacific Ocean. *Frontiers in Marine Science*, *10*, 1137064.
2. Breider, F., Yoshikawa, C., Abe, H., Toyoda, S., & Yoshida, N. (2015). Origin and fluxes of nitrous oxide along a latitudinal transect in western North Pacific: Controls and regional significance. *Global Biogeochemical Cycles*, *29*(7), 1014-1027.
3. Charpentier, J., Farias, L., Yoshida, N., Boontanon, N., & Raimbault, P. (2007). Nitrous oxide distribution and its origin in the central and eastern South Pacific Subtropical Gyre. *Biogeosciences*, *4*(5), 729-741.
4. Elling, F. J., Könneke, M., Mußmann, M., Greve, A., & Hinrichs, K. U. (2015). Influence of temperature, pH, and salinity on membrane lipid composition and $TEX_{86}$ of marine planktonic thaumarchaeal isolates. *Geochimica et Cosmochimica Acta*, 171, 238-255.
5. Farías, L., Castro-González, M., Cornejo, M., Charpentier, J., Faúndez, J., Boontanon, N., & Yoshida, N. (2009). Denitrification and nitrous oxide cycling within the upper oxycline of the eastern tropical South Pacific oxygen minimum zone. *Limnology and Oceanography*, *54*(1), 132-144.
6. Fujii, A., Toyoda, S., Yoshida, O., Watanabe, S., Sasaki, K. I., & Yoshida, N. (2013). Distribution of nitrous oxide dissolved in water masses in the eastern subtropical North Pacific and its origin inferred from isotopomer analysis. *Journal of*

*Oceanography*, *69*(2), 147-157.

7. Hurley, S. J., Lipp, J. S., Close, H. G., Hinrichs, K. U., & Pearson, A. (2018). Distribution and export of isoprenoid tetraether lipids in suspended particulate matter from the water column of the Western Atlantic Ocean. *Organic geochemistry*, 116, 90-102.

8. Kelly, C. L., Travis, N. M., Baya, P. A., & Casciotti, K. L. (2021). Quantifying nitrous oxide cycling regimes in the Eastern Tropical North Pacific Ocean with isotopomer analysis. *Global Biogeochemical Cycles*, *35*(2), e2020GB006637.

9. Qin, W., Carlson, L. T., Armbrust, E. V., Devol, A. H., Moffett, J. W., Stahl, D. A., & Ingalls, A. E. (2015). Confounding effects of oxygen and temperature on the $TEX_{86}$ signature of marine *Thaumarchaeota*. *Proceedings of the National Academy of Sciences, 112*(35), 10979–10984.

10. Santoro, A. E., Buchwald, C., McIlvin, M. R., & Casciotti, K. L. (2011). Isotopic signature of $N_2O$ produced by marine ammonia-oxidizing archaea. *Science*, *333*(6047), 1282-1285.

11. Schouten, S., Hopmans, E. C., Schefuß, E., & Damsté, J. S. S. (2002). Distributional variations in marine crenarchaeotal membrane lipids: a new tool for reconstructing ancient sea water temperatures?. *Earth and Planetary Science Letters*, 204(1-2), 265-274.

12. Toyoda, S., Kakimoto, T., Kudo, K., Yoshida, N., Sasano, D., Kosugi, N., ... & Morimoto, S. (2021). Distribution and production mechanisms of $N_2O$ in the western Arctic Ocean. *Global Biogeochemical Cycles*, *35*(4), e2020GB006881.

13. Valentine, D. L. (2007). Adaptations to energy stress dictate the ecology and evolution of the Archaea. *Nature Reviews Microbiology*, 5(4), 316-323.
14. Yamagishi, H., Yoshida, N., Toyoda, S., Popp, B. N., Westley, M. B., & Watanabe, S. (2005). Contributions of denitrification and mixing on the distribution of nitrous oxide in the North Pacific. *Geophysical Research Letters*, *32*(4).
15. Yamagishi, H., Westley, M. B., Popp, B. N., Toyoda, S., Yoshida, N., Watanabe, S., ... & Yamanaka, Y. (2007). Role of nitrification and denitrification on the nitrous oxide cycle in the eastern tropical North Pacific and Gulf of California. *Journal of Geophysical Research: Biogeosciences*, *112*(G2).
